# Antisense-only animal models of *C9ORF72* ALS/FTD: Blocking antisense DPR translation rescues disease phenotypes

**DOI:** 10.64898/2026.12.28.777114

**Authors:** Nidhi Sharma, Ghanashyam D. Ghadge, Yena Woo, Yoshifumi Sonobe, Tianyu Cao, Karen Ling, Ignacio Pozo Cabanell, Jessica Mann, Janani Parameswaran, Yihan Chen, Paymaan Jafar-nejad, Jie Jiang, Raymond P. Roos, Philip C. Wong, Leonard Petrucelli, Paschalis Kratsios

**Author notes:** equal contribution (Nidhi Sharma, Ghanashyam D. Ghadge).

## Abstract

The *C9ORF72* hexanucleotide repeat expansion is the most common genetic cause of amyotrophic lateral sclerosis (ALS) and frontotemporal degeneration (FTD). Through bidirectional transcription, it generates sense G_4_C_2_ and antisense C_4_G_2_ transcripts - each producing toxic dipeptide repeat proteins (DPRs). Failed clinical trials targeting sense-strand transcripts suggest that antisense-derived pathology may be an underappreciated disease driver. Here, we developed *C. elegans* and mouse models exclusively expressing 35 C_4_G_2_ antisense repeats in the absence of sense-strand pathology. These complementary models recapitulate key hallmarks of *C9ORF72* ALS/FTD, including reduced lifespan, motor deficits, hyperactivity, neuromuscular junction pathology, TDP-43 nuclear loss, and astrogliosis. Hence, C_4_G_2_ antisense repeats are sufficient to drive disease *in vivo*. Start-codon mutations identified poly-PR, not poly-PG or antisense RNA, as the primary driver of disease, supporting poly-PR synthesis as a therapeutic target. Altogether, we provide two versatile in vivo platforms for antisense-directed drug discovery in *C9ORF72* ALS/FTD.

## INTRODUCTION

Amyotrophic lateral sclerosis (ALS) and frontotemporal dementia (FTD) are devastating neurodegenerative diseases that exist on a clinical and pathological continuum. The most common genetic cause of both conditions - accounting for approximately 40% of familial and 5-10% of sporadic ALS, and 25% of familial and 2-6% of sporadic FTD cases - is an intronic hexanucleotide repeat expansion in the *C9ORF72* gene^1,2^. *C9ORF72* ALS/FTD is one of the > 40 repeat expansion disorders described to date, including Huntington’s disease, myotonic dystrophy, and several spinocerebellar ataxias ^3,4^. Healthy individuals typically carry fewer than 20 GGGGCC (G_4_C_2_) repeats, whereas ALS/FTD patients harbor hundreds to thousands of repeats. This expansion is thought to cause disease through three non-mutually exclusive mechanisms: haploinsufficiency due to reduced C9ORF72 protein expression; a gain of toxicity from repeat-containing sense (G_4_C_2_) or antisense (C_4_G_2_) RNA species; and toxicity from dipeptide repeat (DPR) proteins generated by translation of these RNAs^5,6^.

The *C9ORF72* repeat undergoes bidirectional transcription, generating sense G_4_C_2_ and antisense C_4_G_2_ repeat-containing RNA. Both transcripts have been associated with gain-of-toxicity mechanisms by, for example, sequestering RNA binding proteins or activating the integrated stress response pathway ^7–9^. The sense G_4_C_2_ transcript produces poly-GA, poly-GR, and poly-GP via Repeat Associated Non-AUG (RAN) translation^10–14^. On the other hand, the antisense C_4_G_2_ transcript produces poly-PR and poly-PG via AUG-mediated translation^13,15^, whereas the start codon for poly-PA remains unknown. All these DPRs accumulate as neuronal inclusions in postmortem *C9ORF72* ALS/FTD brain tissue^5,16–18^. The arginine-rich DPRs, poly-GR (sense-derived) and poly-PR (antisense-derived), are consistently the most toxic species across cell culture, *Drosophila*, and several mouse models. They disrupt nucleocytoplasmic transport, impair ribosome function, alter chromatin organization, and induce TDP-43 pathology^19–21^. Among the remaining DPRs, poly-GA is the most abundant and highly amyloidogenic in patient tissue^17,22,23^, poly-GP is generally considered the least toxic ^20,24,25^, and poly-PA remains poorly studied^5^.

Two independent clinical trials, BIIB078 and WVE-004, aimed at selectively reducing sense G_4_C_2_ transcripts failed to provide clinical benefit despite demonstrating robust target engagement^26–28^. However, the trials spared the antisense C_4_G_2_ transcript, raising the fundamental question of whether the sense transcript and its DPRs alone are the primary drivers of neurodegeneration. Antisense C_4_G_2_ RNA and its DPRs are detected in multiple CNS regions of patients ^16,17,29–31^, yet they have been studied far less than their sense counterparts.

To address this knowledge gap, *in vivo* models are needed that can distinguish sense- from antisense-triggered toxicity. This has been partially addressed to date, as the ALS/FTD field has predominantly focused on studying the pathogenicity of sense G_4_C_2_ repeats. Previous work in *C. elegans, Drosophila*, and mice employed G_4_C_2_ “pure repeat” transgenes that express sense RNA and its DPRs (poly-GA, poly-GP, poly-GR), but not antisense RNA or DPRs^32–37^. Mouse models that express pure G_4_C_2_ repeats through BAC transgenesis or AAV9 delivery are more physiologically relevant, but they produce both sense and antisense RNA and all five DPRs, so they cannot separate sense (G_4_C_2_)- from antisense (C_4_G_2_)-derived toxicity^38–41^. Pure-repeat animal models that solely express antisense RNA and its DPRs (poly-PR, poly-PG, poly-PA) without sense products are lacking, so it remains untested whether antisense C_4_G_2_ repeats are sufficient to cause *C9ORF72* ALS/FTD phenotypes *in vivo*.

The contribution of antisense RNA in *C9ORF72* ALS/FTD pathogenesis remains unclear. In *Drosophila*, antisense C_4_G_2_ repeat RNAs interrupted by stop codons to block DPR translation cause no deficits^42^. In contrast, similar constructs cause motor axonopathy in zebrafish^43^, and antisense RNA has been linked to integrated stress response and TDP-43 pathology^9,44^. On the other hand, antisense DPR toxicity is well established. Studies expressing codon-optimized poly-PR or poly-PG without any repeat RNA consistently show that poly-PR is more toxic than poly-PG^20,24,35,45–48^. However, these models express a single antisense DPR in isolation, without antisense RNA, other antisense DPRs, or regulatory sequences that govern translation. Hence, the relative contributions of antisense RNA and its DPRs to disease *in vivo* remain unresolved. During the preparation of this work, a recent study showed that mutating the start codon that initiates sense DPR translation rescues disease phenotypes in G_4_C_2_ sense-repeat mouse models, identifying sense DPRs, rather than sense RNA, as the primary drivers of pathology^49^. An analogous strategy to dissect antisense RNA from antisense DPR toxicity *in vivo* has not been established. Addressing this gap is a critical next step for the field - one with direct implications for the design of antisense-directed therapies and for the development of experimental platforms suitable for drug discovery targeting this underexplored arm of *C9ORF72* pathogenesis.

To investigate the neurotoxic effects specifically linked to the expanded C_4_G_2_ antisense repeat, we generated transgenic *C. elegans* and AAV-based mouse models that produce antisense RNA and its DPRs in the absence of sense-strand pathology. In both models, we observed DPR accumulation, reduced lifespan and locomotion defects, indicating that the C_4_G_2_ antisense repeats are sufficient to drive disease pathogenesis. In mice, we demonstrate that expression of 35 C_4_G_2_ antisense repeats in the CNS leads to key molecular, cellular, and behavioral hallmarks of *C9ORF72* ALS/FTD, including neuromuscular junction (NMJ) defects, neuronal loss, nuclear TDP-43 loss, astrogliosis, and behavioral hyperactivity.

To tease apart the contributions of antisense repeat RNA and its DPRs, we exploited our previous discovery that identified AUG start codons necessary for poly-PR and poly-PG synthesis^13,15,50^. We engineered AAV9 vectors in which two-nucleotide substitutions convert the start codons to stop codons, selectively abolishing translation of poly-PG alone or both poly-PG and poly-PR while preserving antisense RNA expression. This revealed that poly-PR, but not poly-PG or antisense repeat RNA, are the primary drivers of reduced survival and disease phenotypes in our mouse model of 35 C_4_G_2_ antisense repeats.

The *C. elegans* and mouse models described here represent versatile and complementary platforms for disease modeling and therapeutic discovery. Together, our findings indicate that the C_4_G_2_ antisense repeats are sufficient to drive *C9ORF72* ALS/FTD pathogenesis, establish precise translational block of an antisense DPR (poly-PR) as a promising therapeutic strategy, and provide new experimental platforms to accelerate drug discovery efforts for this devastating disease.

## RESULTS

### Generation of *C. elegans* models expressing 35 C_4_G_2_ antisense repeats

Prior *in vitro* and *in vivo* studies primarily employed codon-optimized constructs to assess antisense DPR toxicity^20,24,35,45–48^. Here, we employed a “pure-repeat” approach to generate *C. elegans* models that selectively expresses antisense repeat RNA and DPRs in all somatic cells. To this end, we generated constructs expressing either two (2xC_4_G_2_; control) or 35 copies (35xC_4_G_2_; disease-mimicking) of the C_4_G_2_ antisense repeat under the control of the pan-somatic *snb-1* promoter, which is highly expressed in all *C. elegans* neurons and lowly expressed in other tissues^32^ (**Fig. 1a**). Each construct carries 360 nucleotides of the human *C9ORF72* intronic sequence immediately upstream of the antisense C_4_G_2_ repeat (**Fig. 1a**), as this sequence contains initiation codons for antisense DPR translation^13,15^. To monitor antisense DPR expression, we inserted GFP into the open-reading frame of each DPR (poly-PR, poly-PG, and poly-PA). In total, we generated three controls (2xC_4_G_2_-PR::GFP, 2xC_4_G_2_-PG::GFP, 2xC_4_G_2_-PA::GFP) and three disease-mimicking (35xC_4_G_2_-PR::GFP, 35xC_4_G_2_-PG::GFP, 35xC_4_G_2_-PA::GFP) constructs. Each was micro-injected into *C. elegans* to establish multiple independent lines (**Fig. S1**).

**Fig. 1.**
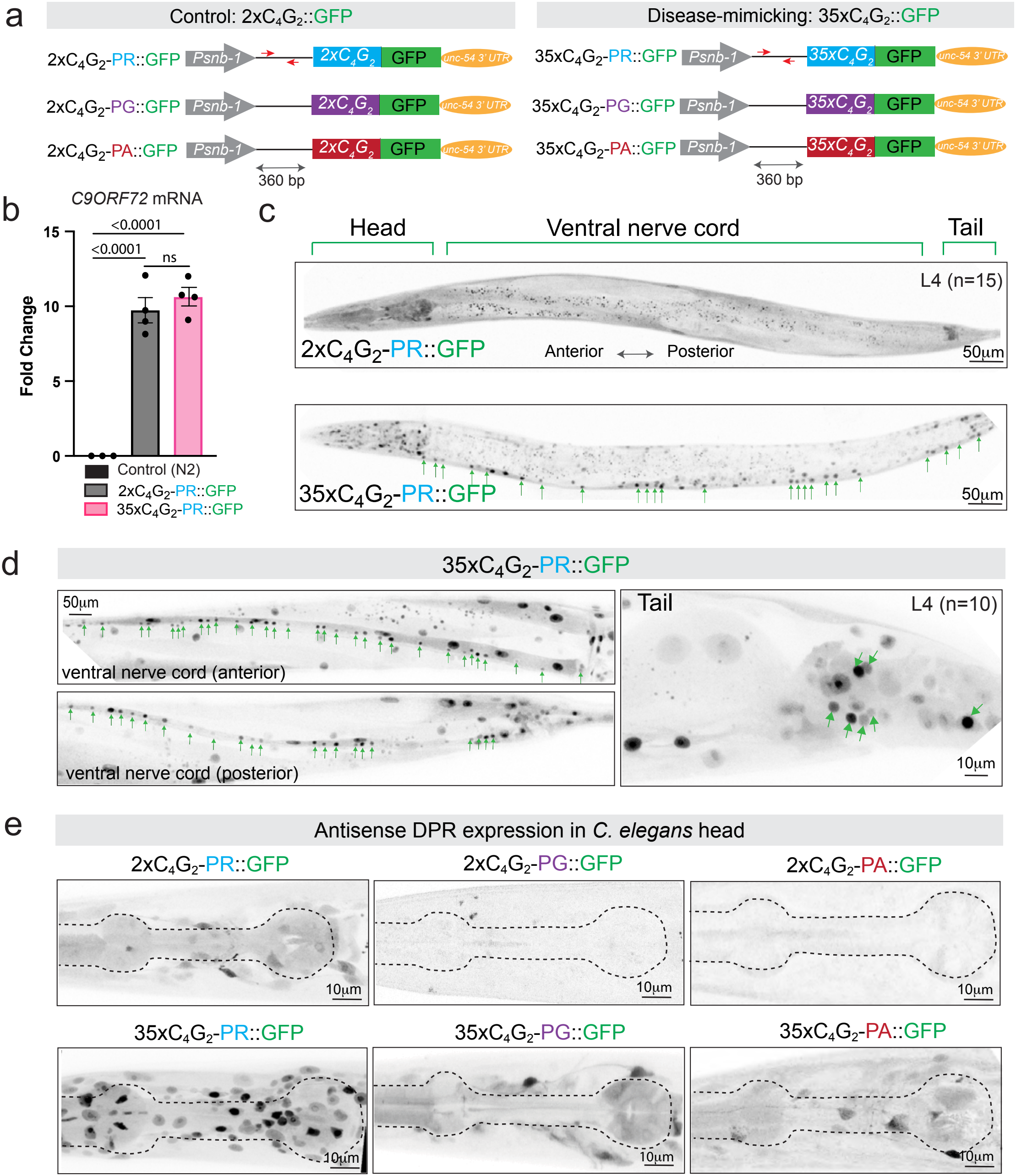
Novel *C. elegans* models expressing 35 C_4_G_2_ antisense repeats. a) Antisense transgenic construct expressing 2 or 35 C_4_G_2_ repeats under the pan-somatic *Psnb-1* promoter, fused to GFP in the PR (blue), PG (purple) and PA (red) reading frame. RT-qPCR primers flanking 360bp intronic sequence (red arrows). b) RT-qPCR analysis of antisense C_4_G_2_ RNA in N2 (control), 2xC_4_G_2_-PR::GFP and 35xC_4_G_2_-PR::GFP animals, normalized to *unc-119* (n = 3-4 biological replicates/genotype). c, d) Representative images of poly-PR::GFP (green arrows) in ventral nerve cord (VNC), and tail at L4 stage. n = 10 and 15 animals/genotype, respectively. (e) Confocal images of L4 heads showing poly-PR::GFP, poly-PG::GFP, and poly-PA::GFP in 2XC_4_G_2_ and 35XC_4_G_2_ animals (n = 20/genotype). Data are mean ± s.e.m; one-way ANOVA with Šídák’s multiple comparison test; ns, not significant (b). Scale bar,50 μm (c, d) and 10 μm (d, e).

We confirmed the presence of antisense C_4_G_2_ transcripts by RT-qPCR and found similar expression levels between 2xC_4_G_2_-PR::GFP and 35xC_4_G_2_-PR::GFP animals (**Fig. 1b**). Exploiting the optical transparency of *C. elegans*, we next imaged intact animals expressing GFP-tagged poly-PR, one of the most neurotoxic DPRs^19,24,35,45,51,52^. We detected robust PR::GFP expression in 35xC_4_G_2_-PR::GFP compared to 2xC_4_G_2_-PR::GFP controls at the fourth larval stage (L4), by which all neurons have been generated. Poly-PR::GFP signal was detected throughout the nervous system including head and tail neurons, ventral nerve cord motor neurons necessary for *C. elegans* locomotion, as well as non-neuronal cells (**Fig. 1c-e**). Consistent with prior work on codon-optimized poly-PR being present in the nucleus^46,48,53^, poly-PR::GFP signal was enriched in neuronal nuclei of 35xC_4_G_2_-PR::GFP animals but appeared diffused in the neuronal cytoplasm of 2xC_4_G_2_-PR::GFP controls, suggesting a repeat-length dependent redistribution from the cytoplasm to the nucleus. Immunostaining with an antibody against poly-PR independently confirmed poly-PR expression in 35xC_4_G_2_-PR::GFP animals (**Fig. S2**). Although we consistently detected poly-PG::GFP in head neurons of 35xC_4_G_2_-PG::GFP animals, we detected weak poly-PA::GFP signal in 35xC_4_G_2_-PA::GFP animals (**Fig. 1e, Figure S1**). Western blotting for a sense DPR (poly-GA) showed no signal in 35xC_4_G_2_-PG::GFP whole animal lysates, suggesting that sense DPRs are not produced in our 35xC_4_G_2_ model (**Figure S3**). Altogether, we generated *C. elegans* animal models that simultaneously express both antisense RNA and antisense DPRs in a pan-somatic manner, enabling a separation between sense and antisense repeat toxicity in the study of *C9ORF72* ALS pathogenesis.

### Progressive poly-PR accumulation in 35xC_4_G_2_-PR::GFP *C. elegans* model

To assess age-dependent accumulation of antisense DPRs, we imaged 35xC_4_G_2_-PR::GFP animals from early larval stages (L1) through late adulthood (day 5 adults), focusing on the head region (**Fig. 2a-b**). Poly PR::GFP signal progressively increased with age in neurons and non-neuronal (muscle, hypodermis) cells, reaching the highest level at L4 animals (**Fig. 2a-b**). This age-dependent poly-PR::GFP aggregation is similar to observations made in mouse models of *C9ORF72* ALS/FTD ^38^. However, we also noticed a significant decline in poly PR::GFP signal by adult day 5 (**Fig. 2a-b**). Although we cannot exclude the possibility that the pan-somatic promoter (*snb-1*) is less active in older animals, our observation is consistent with low poly-PR levels detected in adult mice expressing codon-optimized poly-PR constructs^46^ and in human *C9ORF72* ALS/FTD post-mortem tissue^17,54^, possibly due to poly-PR-dependent neuronal cell loss.

**Fig. 2.**
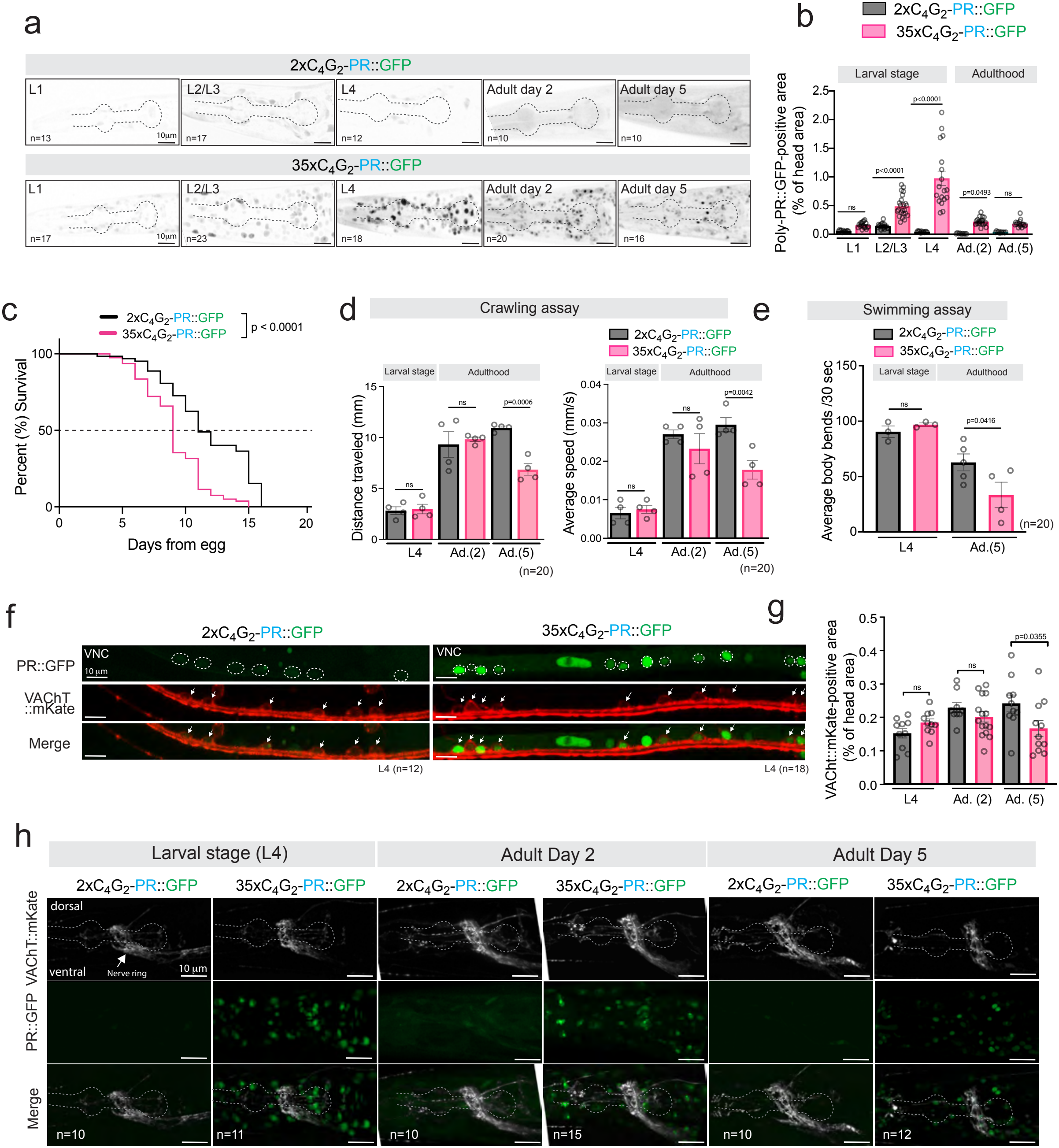
Age-dependent accumulation of poly-PR and locomotion defects in antisense *C9ORF72 C. elegans* model. a) Representative images of poly-PR::GFP in head ganglia of 2XC_4_G_2_ and 35XC_4_G_2_ animals from L1 to adult day 5; dashed outline, pharynx. n per image as indicated. b) Quantification of poly-PR::GFP positive area in head of 2XC_4_G_2_ and 35XC_4_G_2_ animals; each dot represents one animal. c) Kaplan-Meier survival of 2XC_4_G_2_-PR::GFP (KRA 851, n = 57) and 35XC_4_G_2_-PR::GFP (KRA 823, n = 77) animals, pooled from 3 biological replicates (individual replicates, Fig. S4a-b). Mantel-Cox log-rank test; p value as indicated. d, e) Crawling distance, and speed at L4, adult day 2, and adult day 5 (d), and thrashing frequency at L4 and adult day 5 (e). n = 20 animals/genotype/stage for each replicate; each dot represents one independent biological replicate. (d, e) f) Representative images of L4 VNC showing poly-PR::GFP (green; diffuse in 2XC_4_G_2_ (n = 12), nuclear aggregates in 35XC_4_G_2_ (n = 18; dashed circles) and UNC-17/VAChT (red; arrowheads, positive cell bodies). g) Quantification of VAChT::mKate-positive area (% head area) in the nerve ring, across genotypes and stages. Sample sizes as in (h). h) Nerve ring images of UNC-17/VAChT (white), poly-PR::GFP (green), and merge at L4, adult day 2, and adult day 5. n as indicated. Statistical comparisons used one-way ANOVA with Šidák’s multiple comparisons test unless otherwise stated; p values as shown (b, d, e, and g); ns, not significant. Data are mean ± s.e.m. Scale bars, 50 μm (a), 10 μm (f,h)

### Reduced lifespan and late onset motor deficits in the 35xC_4_G_2_ *C. elegans* model

To evaluate effects at the organismal and behavioral level, we conducted lifespan and locomotion assays. We observed a significant reduction in the median survival of 35xC_4_G_2_ animals compared to 2xC_4_G_2_ controls (**Fig. 2c**, **Fig. S4a-b**). To assess possible effects on locomotion, animals were tested at larval (L4) and adult (days 2 and 5) stages (**Fig. 2d**). First, we analyzed crawling behavior using an automated worm tracking system (see Methods). Compared to controls, 35xC_4_G_2_ animals showed reduced speed and distance traveled at adult day 5, but not earlier (L4 or day 2), indicating the emergence of late onset motor impairment (**Fig. 2d**). Next, we quantified body bends in a swimming assay and again found an adult onset (day 5) decrease in 35xC_4_G_2_ animals compared to 2xC_4_G_2_ controls (**Fig. 2e**). We conclude that expression of 35 C_4_G_2_ antisense repeats leads to reduced lifespan and adult-onset motor deficits in *C. elegans*.

The motor deficits could reflect compromised function of cholinergic motor neurons in the ventral nerve cord, which are essential for *C. elegans* locomotion^55–57^. Supporting this possibility, we found nuclear accumulation of poly-PR::GFP in cholinergic nerve cord motor neurons (labeled with UNC 17/VAChT::mKate2) of 35xC_4_G_2_PR::GFP animals (**Fig. 2f**).

Given that expression of the antisense C_4_G_2_ repeats is driven by a pan-somatic promoter (*snb 1)*, we asked whether other neuron types are affected in this *C. elegans* model. First, we analyzed cholinergic neurons in the head, which represent ∼50% of all *C. elegans* head neurons ^58^. We found a significant reduction in UNC 17/VAChT::mKate2 fluorescent signal in head neurons at adult day 5, but not at earlier time points (**Fig. 2g-h**). Because *unc-17* encodes the vesicular acetylcholine transporter (VAChT), this reduction likely suggests an adult-onset impairment in the ability of head cholinergic neurons to package acetylcholine into synaptic vesicles. Such impairment could indirectly lead to the observed adult-onset motor deficits because several head cholinergic neurons innervate directly nerve cord motor neurons^59^. Next, we evaluated the structural integrity of head sensory neurons using the DiI dye filling assay at larval (L4) and adult (days 2 and 5) stages, and found that these neurons are largely preserved in this antisense 35xC_4_G_2_ animals *C. elegans* model (**Fig. S5**). Hence, we identified both disease-vulnerable and disease-spared cellular populations in our *C. elegans* model of antisense C_4_G_2_ repeats. Importantly, our findings indicate that the C_4_G_2_ antisense repeats, in the absence of sense-derived toxicity, are sufficient to drive disease pathogenesis *in vivo.* We note, however, that our *C. elegans* model cannot distinguish between the individual contributions of antisense RNA and DPRs to disease phenotypes.

### Generation of a mouse model expressing 35 C_4_G_2_ antisense repeats

To study C_4_G_2_ antisense repeat toxicity in a mammalian model, we engineered adeno-associated viral (AAV9) shuttle vectors that express either two (2R; control) or 35 (35R; disease-mimicking) C_4_G_2_ antisense repeats under the control of the ubiquitous CMV promoter (**Fig. 3a**). In both constructs, we included the 1000 bp-long intronic sequence that precedes the repeat in human *C9ORF72* ^15^. To facilitate detection of each DPR, epitope tags were incorporated in the corresponding open reading frame: HA for poly-PR, MYC for poly-PG, and FLAG for poly-PA (**Fig. 3a**). Following transfection of the 35R construct into human embryonic kidney (HEK293), we detected robust production of poly-PR and poly-PG, but not poly-PA using antibodies that detect these DPRs directly or their epitope tags (**Figure S6**). The successful detection of poly-PR and poly-PG, as well as the lack of poly-PA expression are both consistent with two prior *in vitro* studies that utilized similar constructs^13,15^. We surmise that the cellular environment of HEK293 cells does not provide the regulatory factors required to support poly-PA synthesis.

**Fig. 3.**
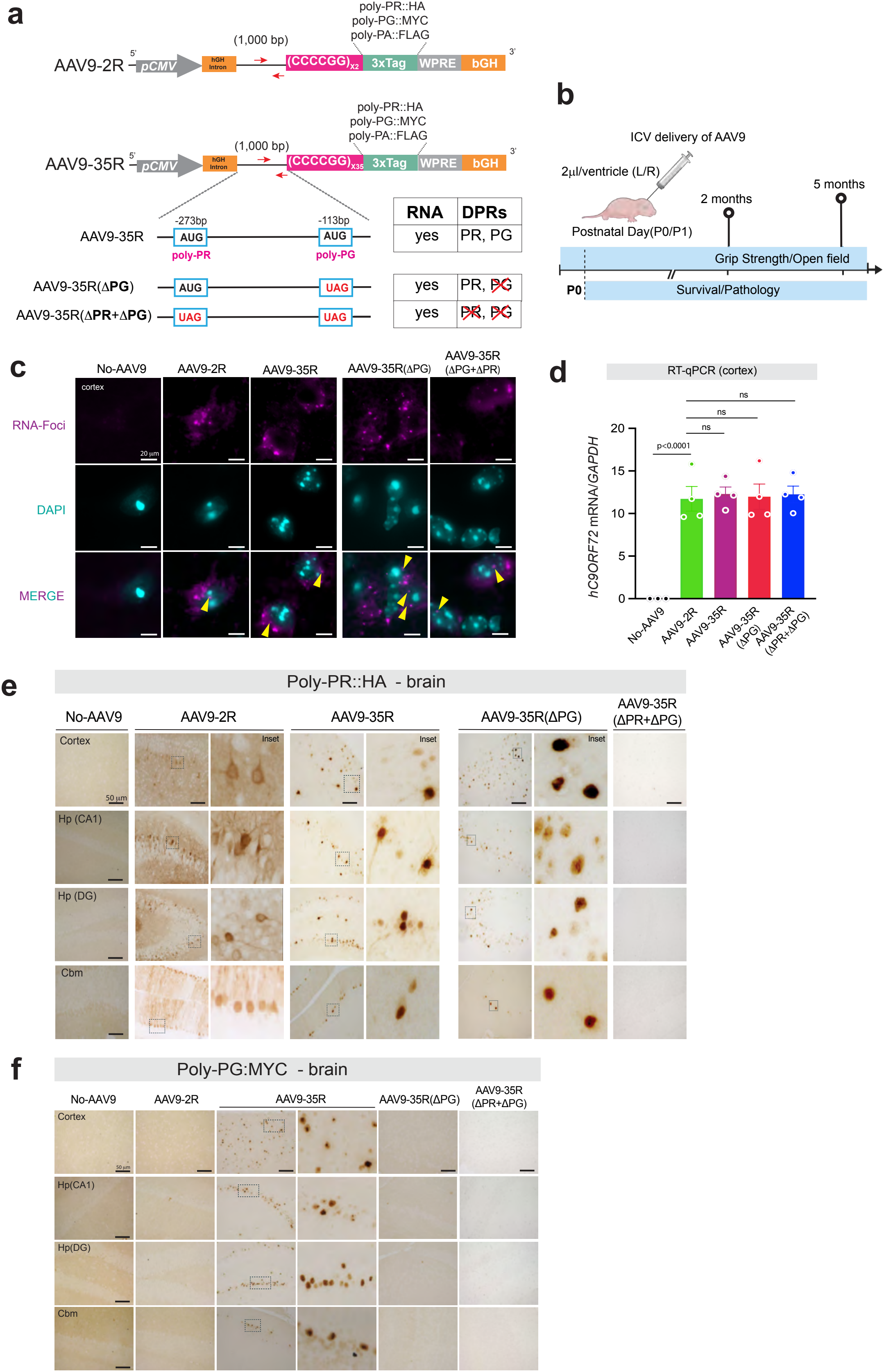
A novel AAV9-based mouse model expressing 35 C_4_G_2_ antisense repeats. a) Schematic of AAV9 constructs containing 2 or 35 antisense C_4_G_2_ repeats and 1 kb of human *C9ORF72* intronic sequence. HA, Myc and FLAG tags are in frame with antisense DPRs poly-PR, poly-PG and poly-PA, respectively. Red arrows show primer location to detect antisense *C9ORF72* mRNAs. AUG-to-UAG mutations prevent translation of the indicated DPRs while preserving repeat RNA. b) Experimental design: Intracerebroventricular (ICV) injection at postnatal day (P) 0–1 in C57BL/6J mice; analyzed for behavior, survival, neuropathology and molecular analysis at 2 and 5 months. c) RNA-FISH for antisense C_4_G_2_ RNA (magenta), DAPI (cyan) in cortical sections at 2 months. Arrowheads indicate RNA foci within or adjacent to the nucleus. n = 3 mice/condition, 4 sections/mouse. Scale bar, 20 μm. d) RT-qPCR of human *C9ORF72* transcript in cortex at 2 months, normalized to *GAPDH*. (n = 4 mice/group); bars, mean ± s.e.m. One-way ANOVA with Dunnett’s multiple comparison test; exact p values shown; ns, not significant. e-f) Immunohistochemistry for poly-PR (anti-HA; e) and poly-PG (anti-MYC; f) in cortex, hippocampal CA1 [Hp(CA1)], dentate gyrus [Hp(DG)] and cerebellum (Cbm) at 2 months. (n = 3 mice/group). Dashed boxes indicate higher magnification in insets. Scale bars, 50 μm.

Next, we produced recombinant AAV9 vectors using the 2R and 35R shuttle constructs. We performed intracerebroventricular (ICV) injections of the 2R and 35R vectors in neonatal mice (P0-P1) (**Fig. 3b**), herein referred to as AAV9-2R and AAV9-35R, respectively. Mice were sacrificed at 2 and 5 months to enable longitudinal molecular and behavioral analyses. We detected antisense RNA foci in the cortex of AAV9-2R and AAV9-35R two-month-old mice, but not in uninjected controls (**Fig. 3c**). Reverse transcription quantitative PCR (RT-qPCR) showed similar levels of human *C9ORF72* antisense RNA transcripts in the cortex of AAV9-2R and AAV9-35R mice (**Fig. 3d**). We note that expression of the endogenous mouse *C9orf72* gene was not altered in the cortex of AAV9-2R or AAV9-35R mice at two months (**Fig. S7**).

To evaluate antisense DPR expression *in vivo*, we performed immunohistochemistry using an HA antibody to detect poly-PR::HA. Compared to AAV9-2R or uninjected control mice, we observed poly-PR signal in the cortex, hippocampus, cerebellum and spinal cord of 2-months-old 35R animals (**Fig. 3e, 6a**), consistent with observations in postmortem *C9ORF72* ALS/FTD patient tissue^30,60^. Like our 2xC_4_G_2_-PR::GFP control *C. elegans*, we observed low levels of poly-PR::HA signal diffused in the cytoplasm of cortical, hippocampal, cerebellar and spinal neurons of AAV9-2R control mice, but substantial nuclear accumulation of poly-PR::HA in neurons of AAV9-35R mice (**Fig. 3e-f**). Using NeuN as a nuclear marker of mature neurons^61^, we confirmed poly-PR::HA aggregation in neuronal nuclei of the cortex (**Fig. 4a**), consistent with findings in *C9ORF72* ALS/FTD patient brains and codon-optimized poly-PR mouse models^17,31,47,52^. Although the percentage (%) of poly-PR positive area in the cortex is similar between AAV9-2R and AAV9-35R mice, we found nuclear accumulation of poly-PR::HA specifically in AAV9-35R cortices (**Fig. 4b-c**). Further, the overall NeuN positive area was not altered in AAV9-2R and AAV9-35R mice, but the mean NeuN intensity in poly-PR-expressing cells of the cortex was reduced significantly in AAV9-35R mice (**Fig. 4d-e**). Because this analysis was performed on two-month-old mice, we interpret the reduced NeuN intensity as an early sign of cellular loss of poly-PR-expressing neurons. Lastly, we performed immunohistochemistry using a MYC antibody to detect poly-PG::MYC. We found poly-PG::MYC in cortical, hippocampal, cerebellar, and spinal neurons of two-month-old AAV9-35R mice, but no signal was detected in AAV9-2R or uninjected mice (**Fig. 3f, 6b**). Similar results were obtained with an antibody that specifically recognizes poly-PG (**Fig. S8**). Importantly, we did not detect poly-GA, the most abundant and amyloidogenic sense DPR in ALS/FTD^22^, in the brain of AAV9-35R animals, suggesting that this mouse model does not generate sense strand-derived pathology (**Fig. S9**). Altogether, we detected antisense RNA and two DPRs, poly-PR and poly-PG, in the mouse nervous system, establishing a new model of *C9ORF72* ALS/FTD that separates antisense- from sense-derived toxicity.

**Fig. 4.**
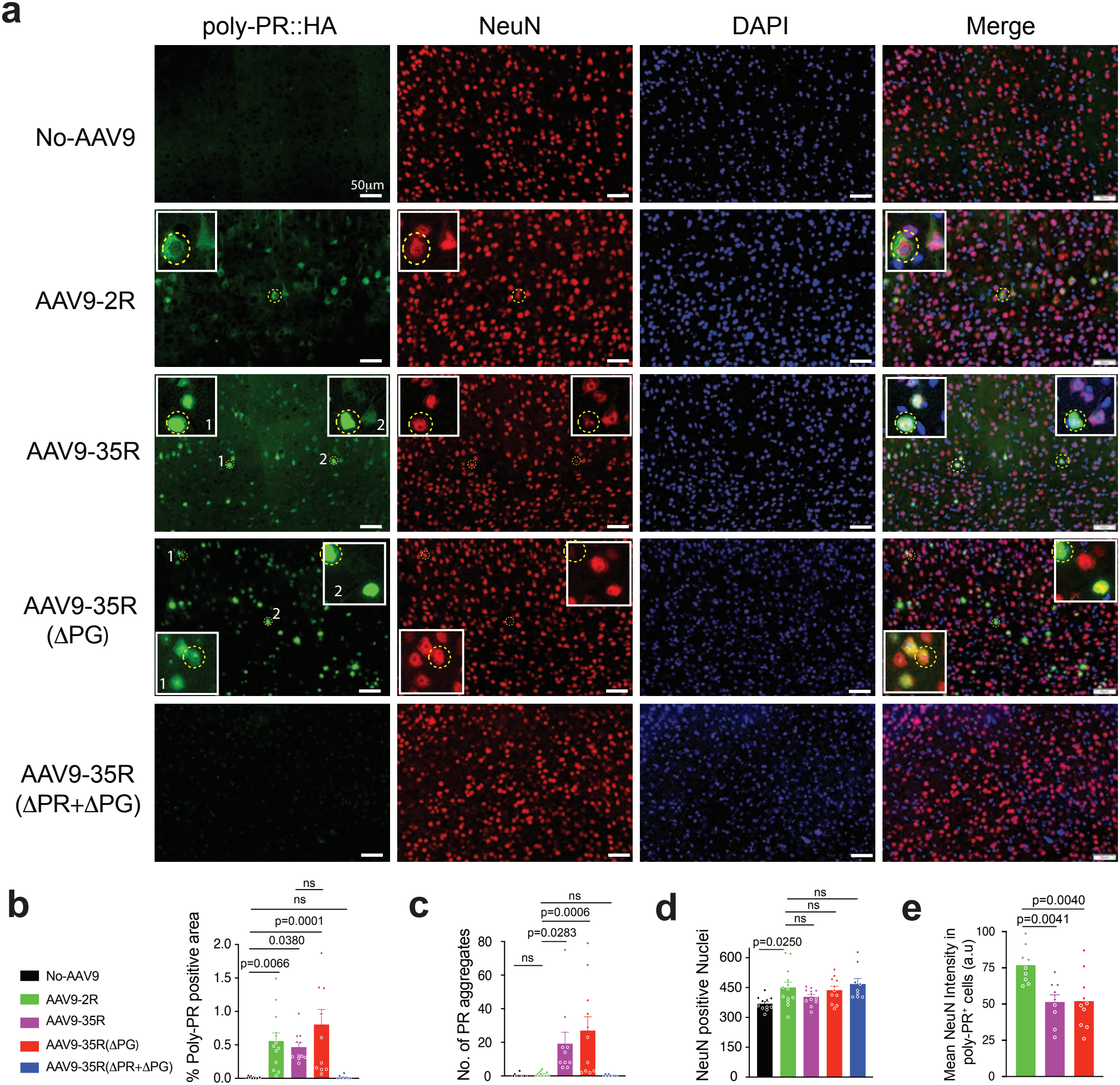
Expression of poly-PR in cortex is associated with neuronal cell loss. a) Representative immunofluorescence images of poly-PR (anti-HA, green), NeuN (red, post-mitotic neurons), and nuclear DAPI (blue) in cortex of mice at 2 months. Scale bar, 50 μm. b-e) Quantification of Poly-PR-positive area (%) (b), poly-PR aggregates/field (c), NeuN-positive nuclei/field (d), and mean NeuN fluorescence intensity in poly-PR expressing cells (e) in cortex of mice at 2 months across indicated groups. Data in b-e are shown as mean ± s.e.m. and each dot represents one cortical field area from 4 different mice. One-way ANOVA followed by Sidak’s multiple comparisons test (c, d), and Dunnett’s multiple-comparisons test (b, e). p values shown for significant comparisons; ns, not significant.

### Reduced lifespan, decreased grip strength and hyperactivity in mice expressing 35 C_4_G_2_ antisense repeats

To determine whether antisense repeat expression recapitulates disease phenotypes, we conducted lifespan and behavioral assays. Compared to AAV9-2R or uninjected control mice, we found that AAV9-35R animals exhibit a shorter lifespan with a median survival of 32 days (**Fig. 5a**). At two months of age, AAV9-35R animals exhibited significantly reduced body weight (**Fig. S10a**), as well as a reduction in brain weight (**Fig. S10c-d**), which suggested that the expanded C_4_G_2_ antisense repeat can cause brain atrophy. To assess neuromuscular function, we measured forelimb and hindlimb grip strength and found a significant reduction in AAV9-35R mice compared with AAV9-2R and uninjected controls at both two and five months of age (**Fig. 5b, 6d, Table S1**). Consistent with this, AAV9-35R mice also showed increased hindlimb clasping at two months (**Fig. 6c, Fig. S10e**). Because of their median survival of just 32 days (**Fig. 5a**), we note that the AAV9-35R animals available for analyses at 2 and 5 months represent survivors of the injected cohort.

**Fig. 5.**
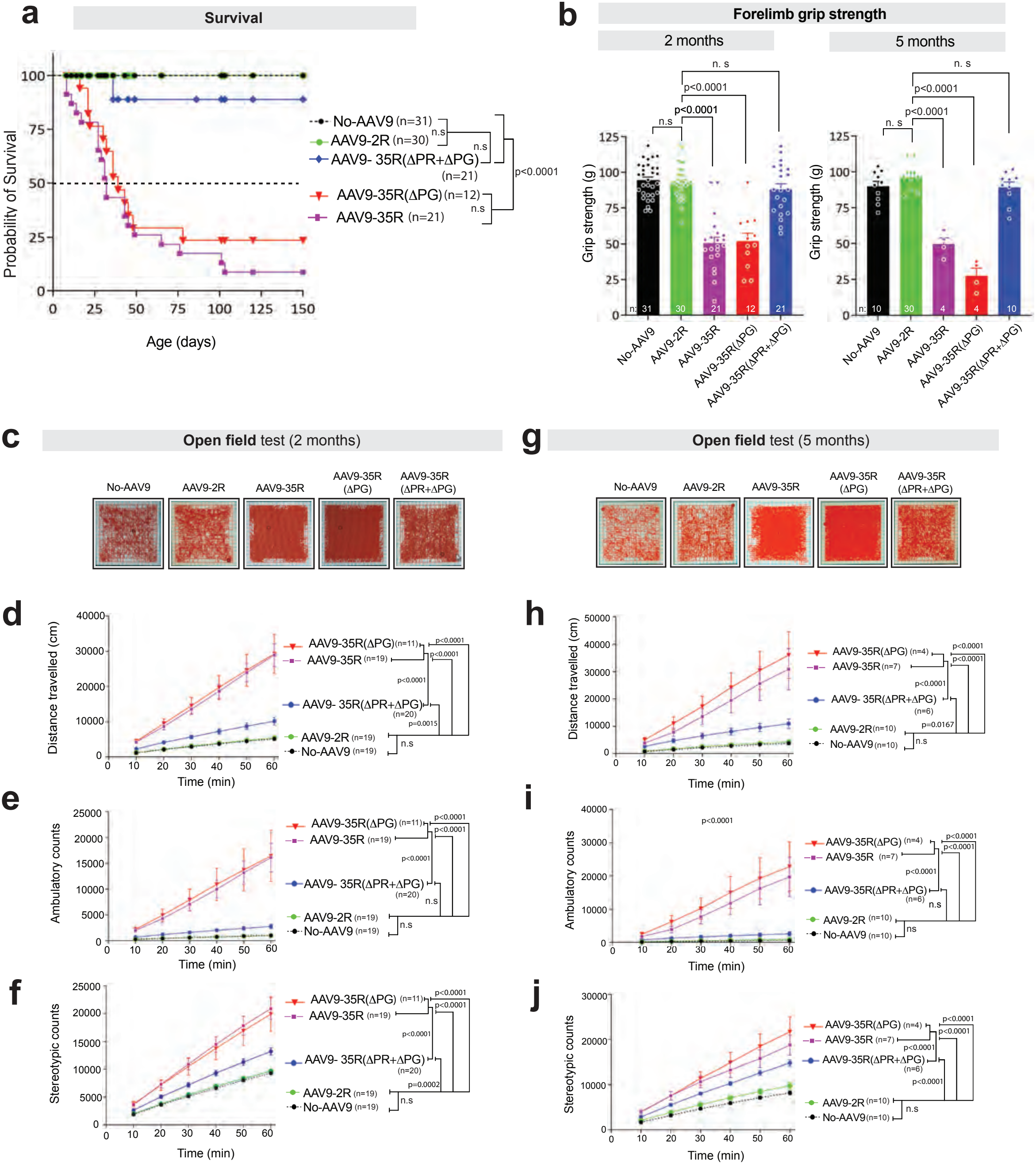
Lifespan and behavioral deficits in AAV9-35R mice. a) Kaplan-Meier survival curves for No-AAV9 (n = 31), AAV9-2R (n = 30), AAV9-35R (n = 21), AAV9-35R(ΔPG) (n = 12), and AAV9-35R(ΔPR+ΔPG) (n = 21) mice from postnatal day 0 to day 150 (P0–P150). Statistical comparisons were performed using Sidak’s multiple comparison test. b) Forelimb grip strength (in grams) at 2 and 5 months across the groups. Each point represents trial average per animal. c, g) Representative track plots recorded during the 60-min open-field test sessions at 2 and 5 months. d, h) Total distance traveled (cm) during the 60-min open-field at 2 and 5 months. e, i) Ambulatory counts, reflecting horizontal locomotor activity recorded at 2 and 5 months. f, j) Stereotypic counts during the open-field test at 2 and 5 months. Data represent mean ± s.e.m. One-way ANOVA with Sidak’s and Tukey’s multiple comparisons test (b) and, two-way ANOVA with Tukey’s multiple comparisons test (d-f, h-j). p-values as indicated, ns; not significant; n as indicated.

**Fig. 6.**
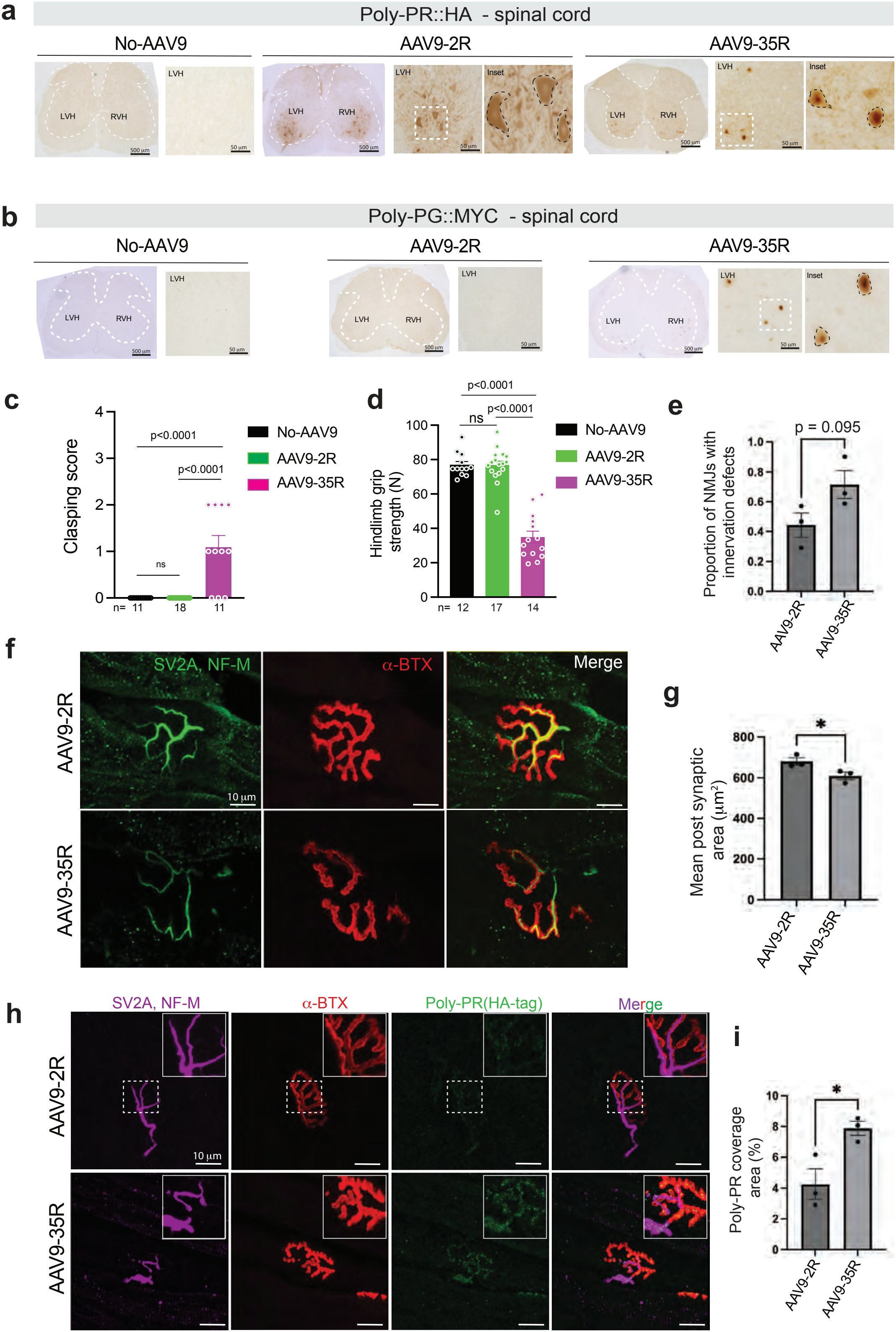
DPR expression in spinal cord and neuromuscular junction (NMJ) defects in AAV9-35R mice. a-b) Representative images of poly-PR::HA and poly-PG::MYC expression in lumbar spinal cord of indicated groups at 2 months. Insets: higher magnification. LVH, left ventral horn; RVH, right ventral horn. Scale bar values as indicated. c) Clasping scores at 2 months. d) Hindlimb grip strength (N) at 2 months. e-g) Gastrocnemius neuromuscular junctions (NMJs) from AAV9-2R and AAV9-35R mice at 2 months, immunostained for presynaptic markers SV2/neurofilament (SV2A, NF-M; green) and postsynaptic acetylcholine receptors (α-bungarotoxin, α-BTX; red). Quantifications in e and g. h) NMJs from AAV9-2R and AAV9-35R mice at 2 months co-stained for SV2A/NF-M (magenta), α-BTX (red), and poly-PR (HA-tag; green). Scale bar, 10 µm. i). Quantification of poly-PR coverage area (%) at NMJs in AAV9-2R versus AAV9-35R mice. N = 3 mice per group, and 28-34 NMJs analyzed per mouse to obtain averages. Data represent mean ± s.e.m. Each point represents one animal. One-way ANOVA with Tukey’s multiple-comparisons test (c, d) and, Student’s unpaired t-test (e, g i), * = p<0.05.(e, g, i); Scale bar, 10 µm (f, h).

We also employed open field analysis and quantified the distance traveled and ambulatory counts as proxies for locomotor activity and exploratory drive within a novel environment. Compared to AAV9-2R controls, AAV9-35R animals displayed increased distance traveled and ambulatory counts at two and five months, indicating hyperactivity (**Fig. 5c**-**i****, Table S1**). In AAV9-35R mice, we also observed an increase in stereotypic counts, a quantitative measure of abnormal repetitive, and seemingly purposeless behaviors (**Fig. 5f**-**j**). These observations are consistent with reports of neuronal hyperexcitability in the brain of *C9ORF72* ALS/FTD patients at early disease stages, as well as in cellular models^62–65^. Altogether, the shorter lifespan, reduced grip strength, and observed hyperactivity indicate that the AAV9-35R mouse model recapitulates key hallmarks of *C9ORF72* ALS/FTD.

### Neuromuscular defects in mice expressing 35 C_4_G_2_ antisense repeats

The hindlimb grip strength and clasping defects prompted us to closely evaluate the neuromuscular junction (NMJ). Immunofluorescence staining of the gastrocnemius muscle for Synaptic vesicle glycoprotein 2A (SV2A), Neurofilament M (NF-M) and the postsynaptic acetylcholine receptor marker α-bungarotoxin (α-BTX) revealed a significant reduction in postsynaptic area in AAV9-35R mice relative to AAV9-2R controls at 2 months of age (**Fig. 6f-g**). This decrease was accompanied by an increased number of NMJs with altered presynaptic morphology, although this difference did not reach statistical significance (**Fig. 6e**). Because we detected antisense DPRs (poly-PR, poly-PG) in the soma of spinal motor neurons (**Fig. 6a-b**), we then asked whether poly-PR accumulates at the NMJ itself. Triple immunofluorescence staining against SV2A/NF-M (nerve terminal), α-BTX (post-synapse), and HA (poly-PR::HA) revealed that poly-PR is present at the NMJ in AAV9-35R mice with a punctate distribution (**Fig. 6h**). Compared to AAV9-2R controls, we found a significant increase in poly-PR coverage area at gastrocnemius NMJs in AAV9-35R mice (**Fig. 6i**). Notably, the NMJ and grip strength defects at the hindlimb, as well as the presence of poly-PR at the NMJ, indicate that ICV delivery of the AAV9-35R vector in the brain at P0 can elicit cellular and behavioral deficits associated with motor neurons of the lumbar spinal cord, arguing for efficient vector diffusion through CSF flow from the brain ventricles to the central canal of the spinal cord. In conclusion, mice expressing 35 C_4_G_2_ antisense repeats demonstrate neuromuscular defects and poly-PR accumulation at the NMJ

### Loss of nuclear TDP-43 in mice expressing 35 C_4_G_2_ antisense repeats

In addition to behavioral and NMJ assays, we conducted molecular analyses focused on TDP-43 (TARDBP), a major player in ALS/FTD pathogenesis^6,66–68^. Immunofluorescence staining of AAV9-35R brain sections at two months revealed reduced expression of nuclear TDP-43 in neuronal nuclei (labeled with NeuN) that showed poly-PR::HA signal (**Fig. 7**). To determine whether this was simply due to reduced transcript abundance, we performed qRT-PCR, but found no difference in endogenous *Tardbp* mRNA levels between AAV-2R and AAV-35R mice (**Fig. S11f**). The reduced nuclear expression of TDP-43 is consistent with prior ALS work; TDP-43 expression is known to decline in neuronal nuclei during early disease stages, and mislocalizes to the cytoplasm later in disease progression^69,70^. Further, postmortem histological analyses indicated a correlation between C_4_G_2_ repeat RNA foci and TDP-43 pathology^71,72^.

**Fig. 7.**
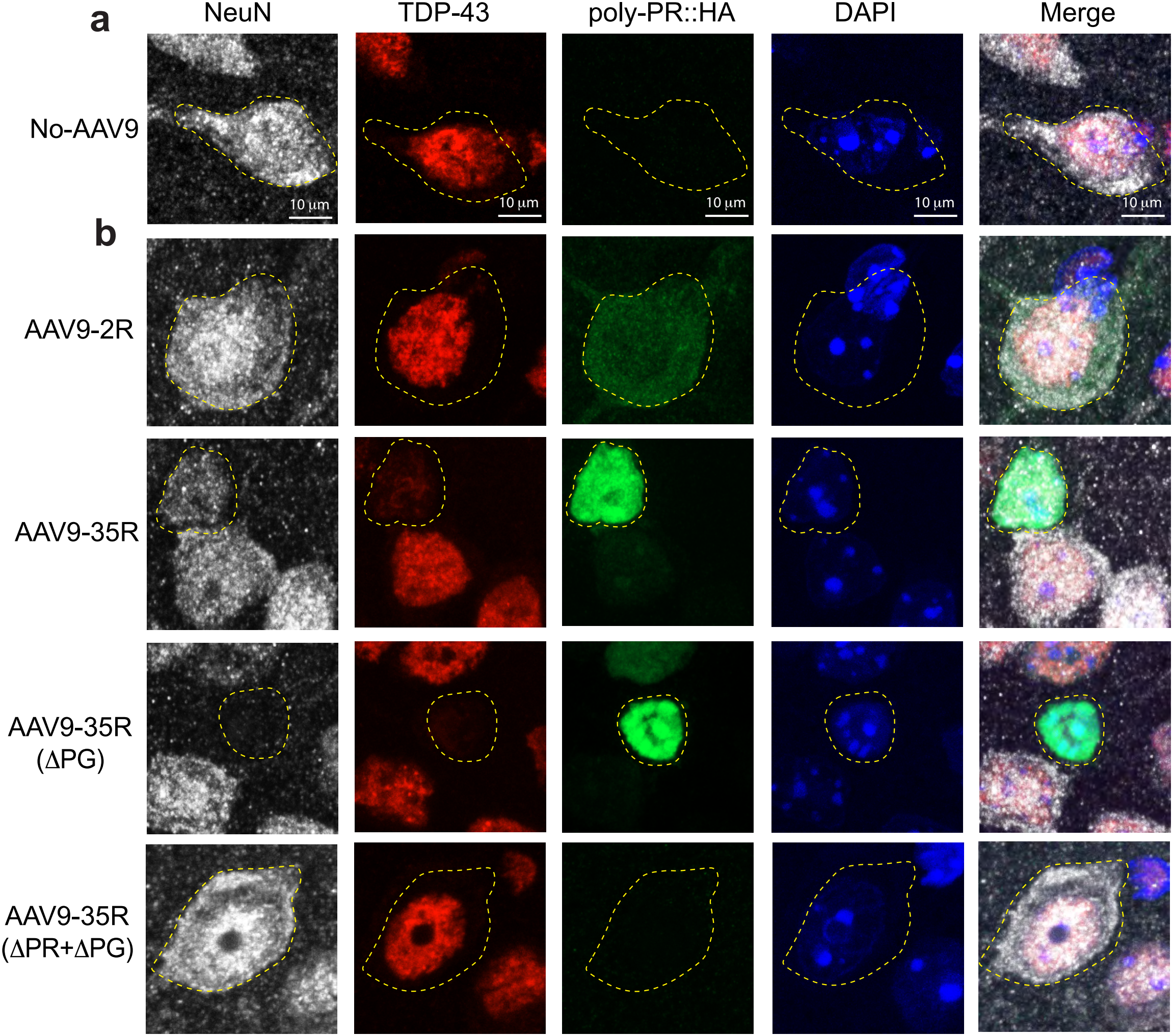
TDP-43 in poly-PR-expressing neurons in the cortex of antisense AAV9-35R mice. Representative confocal images of cortical neurons from indicated groups at 2 months, immunostained for NeuN (gray), TDP-43 (red), poly-PR (anti-HA, green), and DAPI (blue). Dashed outlines, representative neurons. Images are representative of n = 2 mice per group. Scale bars, 10 μm.

Based on the observed loss of nuclear TDP-43, we next tested whether TDP-43 nuclear depletion was accompanied by altered splicing of transcripts known to be regulated by TDP-43. We first quantified by RT-qPCR aberrant inclusion of exon 17b in *Sort1* transcripts, a known TDP-43 splicing target in mice and humans ^73,74^. However, we found no differences in cortical samples from two-month-old AAV9-2R and AAV9-35R animals (**Fig. S11a**). We also evaluated cryptic exon inclusion events in three other previously reported TDP-43 target mRNAs ^75–77^, *Unc13a*, *Adnp2*, and *Ift81*, but found no differences (**Fig. S11c-e**). The lack of an effect may be due to the early time point (two months of age) and the bulk nature of our approach, as a small percentage of cortical nuclei show nuclear depletion of TDP-43 (**Figure 7**). The reduced expression of nuclear TDP-43 together with the NMJ and behavioral deficits indicate the establishment of a mammalian *in vivo* model that uncouples antisense from sense repeat-derived pathology in *C9ORF72* ALS/FTD. Like our *C. elegans* observations, our findings in AAV9-35R mice indicate that the C_4_G_2_ antisense repeats are sufficient to drive disease pathogenesis, underscoring the importance of targeting the antisense strand when considering therapeutic strategies for *C9ORF72* ALS/FTD.

### Reactive astrogliosis in mice expressing 35 C_4_G_2_ antisense repeats

Because neuroinflammation is associated with *C9ORF72* ALS/FTD, we next evaluated reactive astrogliosis and microgliosis in the cortex of AAV9-35R mice using immunohistochemistry against glial fibrillary acidic protein (GFAP) and ionized calcium-binding adapter molecule 1 (IBA1). Astrogliosis and microgliosis were defined as average percentage (%) area of GFAP and IBA1 signal, respectively. Analysis of AAV9-35R cortices showed increased astrogliosis compared to AAV9-2R or uninjected control mice (**Fig. S12**). No detectable difference in microgliosis was observed at 2 months. Hence, expression of 35 C_4_G_2_ antisense repeats in the mouse nervous system is sufficient to cause reactive astrogliosis in the cortex, a pathological feature of *C9ORF72* ALS/FTD.

### Development of mouse models that selectively isolate antisense RNA from antisense DPR toxicity

Because the AAV9-35R mice displayed molecular, cellular, and behavioral hallmarks of *C9ORF72* ALS/FTD, we employed this model to clarify the *in vivo* contributions of antisense RNA and DPRs to disease pathogenesis. We compared these mice with mice injected with additional AAV9 vectors that block translation of antisense DPR species while preserving antisense RNA expression. We leveraged the recent discovery of AUG start codons for poly-PR (at 273 nucleotides upstream of the C_4_G_2_ repeat) and for poly-PG (at 113 nucleotides upstream of the repeat)^13,15,50^ (**Fig. 3a**). Of note, the start codon for poly-PA remains unknown. Next, we mutated two nucleotides to convert the <u>AU</u>G start into a <u>UA</u>G stop codon. In total, we generated two AAV9 vectors: a) AUG → UAG at −113bp to abolish poly-PG translation [AAV9-35R(ΔPG)], and b) AUG → UAG double mutation at −113bp and −273bp to abolish both poly-PG and poly-PR translation [AAV9-35R(ΔPR+ΔPG)] (**Fig. 3a**). We verified by Sanger sequencing that these stop codons were introduced only in the targeted open reading frame, without creating new start codons in the other frames. Transfection of the ΔPG and ΔPR+ΔPG shuttle vectors into HEK293 cells confirmed *in vitro* the blockade of PG and PR+PG translation, respectively (**Fig. S6**).

Next, we determined whether the engineered mutations alter the expression of antisense C_4_G_2_ repeat RNA or the formation of RNA foci *in vivo*. FISH and RT-qPCR demonstrated that antisense C_4_G_2_ repeat transcripts are produced at comparable levels in the cortex of two-month-old AAV9-35R, AAV9-35R(ΔPG), and AAV9-35R(ΔPR+ΔPG) animals (**Fig. 3c**-**d**). Hence, the AUG → UAG start codon mutations do not affect human antisense repeat RNA expression. Further, expression of the endogenous mouse *C9orf72* mRNA also remained unchanged in AAV9-35R(ΔPG) and AAV9-35R(ΔPR+ΔPG) mice (**Fig. S7**).

Upon confirming the presence of human antisense C_4_G_2_ RNA, we evaluated antisense DPR expression at two months of age. We first characterized the AAV9-35R(ΔPG) mice. Using antibodies against MYC (poly-PG::MYC) or poly-PG, we detected no signal in the cortex, hippocampus, and cerebellum (**Fig. 3f**, **Fig. S8**). However, robust poly-PR::HA signal was observed in the brain, confirming that the AUG → UAG mutation at −113bp selectively eliminated poly-PG, but spared poly-PR expression in AAV9-35R(ΔPG) mice (**Fig. 3e**). In AAV9-35R(ΔPR+ΔPG) mice, we detected neither poly-PG::MYC nor poly-PR::HA in the cortex, hippocampus, and cerebellum of these animals (**Fig. 3e-f**, **Fig. S8**). In conclusion, the ΔPG and ΔPR+ΔPG mice produce antisense RNA, but selectively lack the expression of poly-PG, or both poly-PR and poly-PG. Hence, altering two nucleotides within the <u>AU</u>G start codons of poly-PR and poly-PG provides a robust *in vivo* strategy to separate the roles of antisense DPRs and C_4_G_2_ repeat RNA in producing disease-related phenotypes.

### Blocking antisense DPR translation rescues *C9ORF72* ALS/FTD phenotypes *in vivo*

We next evaluated the effects of start codon mutations on *C9ORF72* ALS/FTD-associated phenotypes. First, we conducted survival assays. Compared to AAV9-2R controls, the AAV9-35R (ΔPR+ΔPG) animals mice showed no significant reduction in survival, suggesting poly-PR and/or poly-PG, but not antisense repeat RNAs, as the primary drivers of reduced lifespan in this mammalian model of *C9ORF72* ALS/FTD (**Fig. 5a**). However, there is no statistically significant difference between AAV9-35R (ΔPG) and AAV9-35R animals, indicating that blocking poly-PG has no effect on animal survival (**Fig. 5a**). Because antisense RNA is produced both in AAV9-35R (ΔPG) and AAV9-35R (ΔPR+ΔPG) animals, we attribute the complete rescue of animal survival in AAV9-35R (ΔPR+ΔPG) mice to the blocking of poly-PR synthesis.

Next, we conducted body and brain weight measurements. At two and five months, AAV9-35R (ΔPR+ΔPG) animals showed no significant difference in body and brain weight relative to AAV9-2R controls (**Fig. S10a-c**), suggesting that blocking poly-PR and/or poly-PG rescues these phenotypes independently of antisense RNA expression. To distinguish the contributions of poly-PR and poly-PG, we compared AAV9-35R animals, which produce both DPRs, with AAV9-35R (ΔPG) animals, which produce only poly-PR. We found that both AAV9-35R and AAV9-35R (ΔPG) mice exhibit significantly reduced body and brain weight (**Fig. S10a-d**). Because poly-PG is not produced in AAV9-35R (ΔPG) mice, the data again suggest that poly-PR, but not poly-PG or antisense RNA, is the main contributor to disease in the AAV9-35R model.

We also conducted behavioral analyses to evaluate whether blocking antisense DPR production improves neuromuscular function and locomotor activity. Forelimb grip strength assays at 2 months revealed that AAV9-35R (ΔPR+ΔPG) animals perform comparably to AAV9-2R controls (**Fig. 5b**). On the other hand, we observed a statistically significant reduction in neuromuscular function of AAV9-35R (ΔPG) mice, which reduced even further at 5 months (**Fig. 5b**). These data suggest that poly-PR expression affects grip strength early (at 2 months) and is the primary driver of motor deficits in this mouse model.

Open-field assays revealed hyperactivity in AAV9-35R and AAV9-35R (ΔPG) animals compared to all other groups, as indicated by elevated distance traveled and an increase in ambulatory and stereotypic counts (**Fig. 5c-j**, **Table S1**). Strikingly, blocking both poly-PR and poly-PG [AAV9-35R (ΔPR+ΔPG)] synthesis significantly rescued the hyperactivity phenotypes (**Fig. 5c-j**, **Table S1**). Because poly-PG is not produced in AAV9-35R (ΔPG) mice, we conclude that poly-PR, but not poly-PG or antisense RNA, is the main contributor to the observed hyperactivity.

At the cellular and molecular level, we found that blocking both poly-PR and poly-PG [AAV9-35R (ΔPR+ΔPG)] synthesis also rescued the loss of nuclear TDP-43 in the cortex (**Fig. 7**) and the observed astrogliosis (**Fig. S12**). We did not observe such rescue in AAV9-35R (ΔPG) animals (**Fig. 7**, **Fig. S12**). Altogether, our molecular, cellular and behavioral assays reveal that blocking poly-PR and poly-PG - without altering antisense repeat RNA expression - rescues *C9ORF72* ALS/FTD-associated phenotypes *in vivo.* Because no rescue is observed upon blocking poly-PG alone, we conclude that poly-PR alone, but not poly-PG or repeat RNA, drive disease in the context of this animal model of *C9ORF72* ALS/FTD.

## DISCUSSION

The discontinuation of two independent clinical trials that did not provide benefit - despite robust target engagement of sense G_4_C_2_ transcripts - raised a fundamental question: are the sense transcript and its DPRs the primary drivers of *C9ORF72* ALS/FTD, or do antisense-derived species also contribute significantly to neurodegeneration? To address this question, we developed *C. elegans* and mouse models that specifically isolate antisense- from sense-strand toxicity. They carry 35 C_4_G_2_ antisense repeats and express both antisense RNA and its DPRs, without detectable sense-strand products. These *C. elegans* and mouse models mimic key pathophysiological features of *C9ORF72* ALS/FTD, including reduced lifespan, motor deficits, and, in mice, neuronal loss, NMJ pathology, nuclear TDP-43 loss, hyperactivity, and astrogliosis. Thus, antisense C_4_G_2_ repeats are sufficient to drive disease. Base editing of the start codons for antisense DPRs alleviated disease phenotypes in our mammalian model of *C9ORF72* ALS/FTD, highlighting the therapeutic potential of targeting poly-PR production.

The two models are highly complementary. The short lifespan, genetic tractability, and optical transparency of *C. elegans* make it well suited for high-throughput genetic and pharmacological screens against antisense C_4_G_2_ repeat toxicity. The AAV9 mouse model offers a mammalian system for preclinical testing of antisense-directed interventions, with quantifiable behavioral, histological, and molecular readouts. This is particularly timely because the antisense arm of *C9ORF72* biology remains understudied. Because therapeutic modulation with antisense oligonucleotides (ASOs) requires strand-specific targets, these models allow us to determine the contribution of the antisense strand to *C9ORF72* ALS/FTD pathogenesis.

A key contribution of this study is that antisense C_4_G_2_ repeats alone are sufficient to cause *C9ORF72* ALS/FTD-relevant phenotypes in two evolutionarily distant species, *C. elegans* and mice. Prior work in worms, flies, and mice relied either on (a) codon-optimized constructs that express a single antisense DPR ^47,52^, (b) antisense RNA-only constructs, which lack native regulatory sequences and DPR co-expression ^9,43^, and (c) pure G_4_C_2_ repeat models that produce both sense and antisense RNA and all five DPRs^37–41,47^. Despite advancing our molecular understanding of *C9ORF72* ALS/FTD pathogenesis, these prior models did not permit investigation of the neurotoxic effects exclusively linked to the expanded C_4_G_2_ antisense repeat. Our *C. elegans* and mouse models address this goal by retaining the C_4_G_2_ repeat RNA and parts of the endogenous human intronic sequence, which is known to govern antisense DPR translation^13,15^, and by co-expressing antisense repeat-encoded DPRs, i.e., poly-PR and poly-PG. Because we detected no poly-GA in *C. elegans* and mice, the observed pathology in our models is unlikely to be sense-derived. Current evidence suggests that the same codon initiates translation of poly-GA and the other sense-derived DPRs^12,14,49,78^, so poly-GR and poly-GP are probably not produced in our models either. Complementing prior *C. elegans, Drosophila*, and mouse models that only express sense G_4_C_2_ RNA and its cognate DPRs^32,34,35,37,79^, the *C. elegans* and mouse models described here are the first invertebrate and mammalian models, respectively, that specifically isolate antisense C_4_G_2_ repeat-derived toxicity *in vivo*. An intriguing observation with therapeutic implications is that our antisense models show more severe phenotypes than their sense counterparts. Mice expressing 35 copies of the antisense C_4_G_2_ repeat have a median survival of 32 days (**Fig. 5a**), whereas reduced survival has not been reported in mice expressing 66 or 149 sense G_4_C_2_ repeats via a similar AAV9 strategy ^37,38^. Likewise, *C. elegans* expressing 35 antisense C_4_G_2_ repeats have a shorter lifespan than those expressing 75 sense G_4_C_2_ repeats^32^. The higher toxicity of the antisense repeats is likely due to poly-PR - one of the most toxic DPRs known to impair RNA biogenesis and ribosome function^19,24,80^, disrupt membrane-less organelles^20^, alter heterochromatin organization^46^, and activate p53-dependent neurodegeneration^53^.

Prior studies showed that antisense C_4_G_2_ RNA and antisense DPRs can each drive cellular dysfunction independently of sense-strand pathology. Antisense, but not sense, repeat RNA selectively activates the PKR/eIF2α-dependent integrated stress response^9^, and is sufficient to induce TDP-43 nuclear dysfunction in human iPSC-derived neurons^44^. Codon-optimized poly-PR mouse models show robust *in vivo* neurotoxicity, including motor neuron loss, reduced survival, heterochromatin abnormalities, and increased extracellular matrix proteins^45–47^. However, each of these studies isolated a single molecular species, leaving the relative contributions of antisense RNA and antisense DPRs in the same organism unresolved. Our study overcomes this limitation: a) by generating mice that carry 35 copies of the C_4_G_2_ repeat and thereby express antisense RNA together with its DPRs (poly-PR and poly-PG), and b) by selectively abolishing individual DPRs through start codon editing. Our mouse models provide strong *in vivo* evidence that poly-PR, but not poly-PG or antisense repeat RNA, is the primary driver of neurodegeneration in *C9ORF72* ALS/FTD, consistent with codon-optimized poly-PR mouse models^45–47^. Our data argue that antisense RNA is not neurotoxic *in vivo*, in agreement with reported absence of deficits from stop-codon-interrupted antisense RNA in *Drosophila*^35,42^. However, a contribution of antisense RNA in human neurons, where repeat length and disease stage differ from our mouse model, cannot be excluded.

Mutating just two nucleotides in each AUG start codon to block both poly-PR and poly-PG synthesis alleviated disease phenotypes (e.g., lifespan, brain weight, grip strength, hyperactivity, neuronal loss, nuclear TDP-43, and astrogliosis) even though antisense RNA expression remained unchanged. This indicates that reducing antisense DPR levels alone may be sufficient for neuroprotection. Within antisense DPRs, poly-PR appears dominant; blocking only poly-PG in AAV9-35R (ΔPG) mice left strong disease phenotypes similar to those of AAV9-35R mice. Hence, poly-PR is the primary driver of early grip strength deficits, hyperactivity, neuronal loss, brain atrophy, and TDP-43 nuclear loss. This is consistent with the established toxicity of codon-optimized poly-PR across cellular, *C. elegans, Drosophila*, and mouse systems^19–21,24,35,45–48,53^. Nevertheless, additional future studies are needed to directly compare the contributions of poly-PR and poly-PG, for example, by engineering AAV9-35R (ΔPR) mice. Together, these findings address a longstanding question concerning the relative contributions of antisense RNA and its DPRs *in vivo*, supporting poly-PR synthesis as a priority therapeutic target in *C9ORF72* ALS/FTD.

We caution that our *C. elegans* and mouse models drive CNS expression of 35 antisense C_4_G_2_ repeats, which is far shorter than repeat expansions found in *C9ORF72* ALS/FTD patients. Yet, a limited number of repeats was sufficient to drive strong molecular and behavioral effects. This is likely due to high expression levels of antisense DPRs in our models compared to human *C9ORF72* ALS/FTD tissue, as we employed multi-copy transgenesis in *C. elegans* and AAV9-based delivery in mice. In addition, our mouse model does not involve loss of C9ORF72 protein, which has been shown to accelerate disease progression in mice ^81^. We were also unable to detect poly-PA in our mouse model. Lastly, sense-derived RNA and DPRs are absent by design in our models, so we could not assess how they interact with antisense species to drive disease pathogenesis. Hence, future studies are needed to determine whether blocking antisense-derived DPRs rescues phenotypes in the full disease context.

From a therapeutic standpoint, our findings suggest that selectively targeting antisense DPR production, either by inhibition of poly-PR translation initiation or by neutralizing poly-PR directly, represents a promising therapeutic strategy. Previously, Jiang et al provided a strong rationale for therapeutics specifically targeting the sense DPRs^49^. However, the clinical failure of sense RNA-targeting ASOs (BIIB078, WVE-004) and the antisense DPR neurotoxicity demonstrated herein argue that single-strand approaches are unlikely to be sufficient. A possible reason for the clinical trial failures is that sense RNA-targeting ASOs enhanced the expression of antisense RNA and therefore its cognate DPRs^27^. We therefore propose that combination therapies pairing sense-targeting agents with strategies that block antisense DPR (poly-PR) translation, using strand-specific ASOs, small molecules that interfere with DPR translation initiation, or both may represent a rational path forward for *C9ORF72* ALS/FTD and other repeat expansion disorders. Beyond *C9ORF72* ALS/FTD, studies of fragile X-associated tremor/ataxia syndrome (FXTAS) have likewise suggested that toxic peptides, rather than CGG repeat RNAs, are the main drivers of pathology^82^. Our study together with Jiang et al. converge on a model in which DPR production from both strands drives *C9ORF72* ALS/FTD pathogenesis, with important therapeutic implications for the ever-increasing number of neurological disorders with bidirectional transcription of nucleotide repeat expansions^83^.

## ACKNOWLEDGEMENTS

We thank members of the Kratsios lab (Ian Weigle, Mira Antonopoulos, Honorine Destain, Kay LaPre, Oyunsuvd Bat-Erdene), as well as Dr. Florence Solari and Dr. Richard Penn for comments on the manuscript. *C. elegans* strains were provided by the CGC, which is funded by NIH Office of Research Infrastructure Programs (P40 OD010440). We also thank Mira Bhandari for contributing to the initial stages of the project. This work was supported by a Safadi Program of Excellence in Clinical and Translational Neuroscience award to N.S., a NIH F31NS151920-01 fellowship and a NIH T32GM150375 to Y.W, a NIH T32HD055164 to J.M., a Muscular Dystrophy Association (1458778) and an American Association of Neurology (0000082888) awards to J.P., two NIH grants (R01NS1386056 and R01AG068247) to J.J., a NIH grant (R01NS095969) to P.C.W, two NIHs grants (R35 NS137447 and R01 NS132330) L.P, and a NIH grant (R01NS116365) and Lohengrin Foundation funds to P.K.

## AUTHOR CONTRIBUTIONS

Conceptualization: N.S., G.D.G., P.K.; Methodology: N.S., G.D.G., Y.W., Y.S., T.C., K.L, I.P.C., J.M., J.P., Y.C., P.K.; Investigation: N.S., G.D.G., Y.W., Y.S., T.C., K.L, I.P.C., J.M., J.P., Y.C., P.J., P.K.; Formal analysis: N.S., G.D.G., Y.W., Y.S., T.C., K.L, I.P.C., J.M., J.P., Y.C., P.K.; Visualization: N.S., G.D.G., Y.W., P.K.; Funding acquisition: J.J., R.P.R., P.C.W., L.P., P.K.; Supervision: P.K.; Writing original draft: N.S., G.D.G., P.K.; Writing - review and editing: N.S., G.D.G., Y.W., P.K.

## METHODS

### C. elegans strains

*C. elegans* strains were maintained at 20 or 25 °C on nematode growth medium (NGM) plates seeded with *E. coli* OP50 as food source. Animals were examined at larval and adult stages as indicated in the main text, figures, and figure legends. All *C. elegans* strains used in this study are listed in **Table S2**.

### DNA constructs and generation of transgenic *C. elegans* animals

Templates for plasmid construction of antisense 2xC_4_G_2_ and 35xC_4_G_2_ constructs were previously described^10,32^. The two and 35 C_4_G_2_ repeats are preceded by 360 nucleotides of the 5′ intronic sequences that flank the C_4_G_2_ repeats in the human *C9ORF72* gene. GFP was engineered in frame of poly-PR, poly-PG, or poly-PA, and was followed by the *unc-54* 3′ UTR cassette. The promoter sequence for the *snb-1* gene is described in Sonobe et al^32^. The *unc-54* 3′ UTR was cloned into the XhoI-SacI sites of the plasmids, and GFPnovo2 was inserted at NotI and BamHI sites.

Plasmid DNA was microinjected into the gonad of wild-type *C. elegans* (N2) at 10 ng/µL with co-injection marker pRF::rol-6 (50 ng/µL) and carrier pBluescript (40 ng/µL). Multiple independent extrachromosomal lines were established for each construct. Integrated transgenic lines were generated using the trimethylpsoralen/ultraviolet (TMP/UV) method. Resulting antisense 2xC_4_G_2_ and 35xC_4_G_2_ animals initially carried extrachromosomal arrays; integrated lines were derived and outcrossed three times to N2. All *C. elegans* lines are listed in **Table S2**.

### Microscopy and image acquisition for *C. elegans* studies

Larval and adult animals were anesthetized in 100 mM sodium azide (NaN_3_) and mounted on a 4% agarose pad on glass slides. Fluorescent images of *C. elegans* were acquired using a Zeiss Axio Imager Z2 automated fluorescence microscope and Zeiss LSM 900 confocal system. Z-stacks were captured at 0.5-1.0 µm intervals. Representative images shown are max intensity z-projections. All image reconstruction was performed in Fiji (ImageJ v2.9.0/1.53t). Fluorescent overlay and image cropping was done in Adobe Photoshop 2023 (24.3.0 Release).

### *C. elegans* lifespan assays

The lifespan assays were conducted as previously described^32^. Briefly, synchronized worms at the L4 stage were transferred to NGM plates seeded with OP50 bacteria and maintained at 20 °C. Worms were scored every 2 or 3 days. If the worms did not respond to prodding the head with the worm pick, they were scored as dead worms. If we were unable to find the same number of worms on the plate after 2 days, they were scored as censored worms. The day of timed egg laying was defined as day 0. The experiments were replicated two to three times. The Mantel-Cox log-rank test was performed for statistical analysis using GraphPad Prism software (v10.5.0).

### *C. elegans* microscopy image quantification

For confocal fluorescence quantification of *C. elegans*, z-stack images of the head region were acquired at 0.5-1 µm intervals. Neuronal and non-neuronal cells with nuclear or cytoplasmic signal were counted in individual animals using the automated Particle Analysis function in Fiji/ImageJ^84^ (https://imagej.net/Particle_Analysis). Quantification was performed blind to genotype and condition, with at least 10-15 worms analyzed per group. Identical imaging parameters (exposure time, laser power, gain, and channel acquisition) were applied across all samples. Details of the transgenic reporters, as well as the number and stage of animals analyzed, are provided in the respective figure legends. To quantify the *unc-17*/VChAT marker in the head region, background was first subtracted in Fiji (rolling ball radius = 50 pixels) to reduce noise. For each animal, *unc-17*/VChAT-positive neurons were manually outlined in the head, and the mean fluorescence intensity was measured and recorded.

### *C. elegans* immunocytochemistry

Immunocytochemical staining followed a freeze-crack method described previously^85^. Briefly, worms were fixed in ice-cold acetone (5 min) and ice-cold methanol (5 min). Worms were then transferred using a Pasteur pipette from slides to 20 ml PBS in a conical tube. Worms were pelleted by brief centrifugation (1800xg, 2 min) and PBS was removed. Worms were incubated in 300 μl of blocking solution (PBS containing 0.2% gelatin and 0.25% Triton X-100; hereafter, PGT) for 30 min at room temperature with rolling agitation, followed by overnight incubation at 4 °C with mouse anti-poly-PR primary antibody (1:25 in PGT; EMD Millipore, ABN1354). Worms were washed five times with washing solution (PBS containing 0.25% Triton X-100) and incubated with Alexa Fluor 594-conjugated goat anti-mouse IgG secondary antibody (1:1000 in PGT; Molecular Probes, A-11020) for 3 h at room temperature. Following five washes, worms were mounted on glass slides and imaged on an automated fluorescence microscope (Zeiss, AXIO Imager Z1 Stand).

### Automated *C. elegans* tracking and data acquisition

Locomotion was assessed using an automated infrared motility tracking system (WMicrotracker SMART; Phylumtech) following manufacturer instructions and as described previously^86^. In brief, 20 age-matched synchronized transgenic worms were distributed in 35 mm NGM plates without food and allowed to habituate for 10 min before tracking. Each experiment included 2-3 biological replicates and 1-4 technical replicates with 5 min tracking and 1 min interval. The experiments were conducted at 20°C. Parameters including average speed and distance traveled were extracted and analyzed according to manufacturer instructions and plotted in GraphPad Prism (v10.5.0).

### *C. elegans* swimming/thrashing assay

Synchronized animals were maintained at 20 °C until late L4 or day 5 adult stages. For each genotype and stage, 20 animals per biological replicate were transferred into 100-300 µl M9 buffer on 35 mm NGM plates without food and acclimated for 1 min before recording. Movement was recorded for 30 seconds using a digital camera mounted on a stereomicroscope. Thrashing frequency, defined as body bends per second (one complete change in direction at the mid-body), was quantified from video recordings using the wrMTrck plugin for ImageJ (http://www.phage.dk/plugins/wrmtrck.html). Statistical comparisons were performed using unpaired t tests with Welch’s correction in GraphPad Prism (v10.5.0).

### Western blotting in *C. elegans*

*C. elegans* were washed from plates in M9 buffer, pelleted, and lysed in lysis buffer consisting of 4% urea and 0.5% SDS with 1 × Halt^TM^ Protease and Phosphatase inhibitor Cocktail (ThermoFisher Scientific) followed by pulse sonication. Protein concentration was determined by BCA assay. These lysates were subjected to electrophoresis on 4-20% SDS polyacrylamide gels (Mini-PROTEAN TGX Gels, BIO-RAD) and then transferred to Bio-Rad 0.45 μm PVDF membranes (Biorad). The membrane was blocked with 5% non-fat dry milk in Tris-buffered saline containing 0.05% Tween-20 for 1 h at room temperature and then incubated overnight at 4 °C with primary antibodies against poly-GA (1:1000, MABN889, EMD Millipore) and poly-PR (1:1000; Millipore). Membranes were washed and incubated with HRP-conjugated anti-mouse secondary antibody (1:1000) for 1 hr at room temperature. Total protein was visualized by stain-free imaging as a loading control. Blots were imaged using imaging system (Bio-Rad ChemiDoc).

### *C. elegans* RNA isolation, cDNA synthesis, and RT-qPCR

Total RNA was extracted from *C. elegans* expressing the antisense C_4_G_2_ repeats using TRIzol reagent (Thermo Fisher Scientific), followed by purification with the Direct-zol RNA MiniPrep or MicroPrep kit (Zymo Research; cat. #R2052) per the manufacturer’s protocol and treated with DNase I (Zymo Research; cat. # E1011). One microgram of RNA was used for cDNA synthesis with the SuperScript IV First-Strand Synthesis System (Thermo Fisher Scientific, Cat. # 18091050). Quantitative RT-PCR was performed using Power SYBR Green PCR Master Mix (Thermo Fisher Scientific, cat. # 4367659) with primers listed in **Table S3**, on a QuantStudio 3 Real-Time PCR System (Applied Biosystems). Relative expression was calculated by the ΔΔCt method, normalized to the reference gene (*unc-119*) using the Applied Biosystems qPCR Analysis Module on the ThermoFisher Cloud platform.

### Mouse husbandry

Pregnant C57BL/6 mice were obtained from the Jackson Laboratory (strain # 000664). Both male and female offspring were used in all experiments and were randomly assigned to experimental groups. All animals were housed under standard conditions on a 12h light-12h dark cycle with tightly regulated temperature and humidity along with *ad libitum* access to food (standard mouse chow) and water. All animal procedures were approved by the Institutional Animal Care and Use Committee (IACUC) at the University of Chicago (ACUP protocol # 71772).

### Generation of DNA constructs and AAV9 vectors

We generated AAV9 shuttle vectors expressing either two C_4_G_2_ repeats (AAV9-2R) or 35 C_4_G_2_ repeats (AAV9-35R) with HA, Myc and Flag tags in the reading frames of poly-PR, poly-PG and poly-PA, respectively. Two or 35 C_4_G_2_ repeats with 1000 base pairs of the 5’ flanking region of the human *C9ORF72* gene were inserted into the EcoRI and KpnI restriction sites of the AAV shuttle vector (V423-pFB-CMV-GFP-SV40pA) where GFP was replaced by the intronic (1000bp) sequence of *C9ORF72* gene and the woodchuck hepatitis virus posttranslational regulatory element (WPRE). This shuttle vector cassette contained CMV immediate early enhancer/CMV promoter and the SV40 polyadenylation sequence (SV40 pA). To block poly-PG translation, we mutated the AUG start codon at −113bp upstream of the repeat into stop codon UAG [AAV9-35R(ΔPG)]. To simultaneously block poly-PG and poly-PR translation, we mutated the AUG codons at −113bp and −273bp into stop codons UAG [AAV9-35R(ΔPR+ΔPG)]. All AAVs were packaged with serotype 9 capsid proteins by Virovek, Inc. (Houston, TX). AAVs were stored at − 80 °C until use and diluted with sterile PBS containing 0.001% Pluronic F-68. Diluted virus was spiked with 0.05% trypan blue to identify virus spread in the ventricles. Fidelity of sequence of all plasmids was verified using sequencing (GENEWIZ).

### AAV9 delivery

Neonatal (P0/P1) C57BL/6 mice were cryo-anaesthetized and injected intracerebroventricularly (ICV) with none or either of the AAVs at concentration of 1X10^11^ genome copies (GC) in both ventricles, 2 μl per ventricle. Ten microliter Hamilton syringe (Hamilton, Model 701 RN) with 0.5 inch needle (RN 32 gauge, point style 4) was inserted into the skull ∼2/5 of the distance from lambda suture to each eye at a 30° angle and at a depth of ∼2 mm. AAV solution was injected slowly into each cerebral ventricle and the needle was held in place for an additional ∼5 seconds to prevent backflow. After injections, pups were placed on a heating pad until fully recovered and then returned to their home cages with the dam. Spread of the AAV9 vector was assessed by the spread of trypan blue throughout the ventricles.

### Phenotypic analysis of mice

Mice were observed over time for clinical phenotype such as weight loss, muscle weakness, paralysis and moribund stage or death. Moribund stage was defined as when a mouse cannot right itself within 20 seconds when placed on back. Survival data were analyzed using Kaplan-Meier survival curves with log-rank (Mantel-Cox) test.

### Behavioral assays

The following tests were performed at various time points post injection as indicated in figure legends. All mice were acclimated to the testing room prior to testing and returned to their home cages after each test.

**Open field** chambers were 40 × 40 cm (Med Associates, St. Albans, VT, USA) with lighting at 21 lux. Each chamber was surrounded by black drop cloth obscuring views beyond the chamber. All surfaces within the box were thoroughly cleaned with Clidox disinfectant prior to and after testing. Prior to experimental run, mice were transferred to the room and acclimatized for 20 minutes. Mice were gently placed in the center of the box and allowed to explore the area for 60 min. Infrared beams recorded each animal’s locomotor activity. Mice were tracked for total distance traveled, ambulatory count and stereotypic count.

#### Forelimb grip strength

The muscular strength of forelimbs of mice was measured using a grip strength meter from Bioseb (model BIO-GS3). All experimental groups were tested at the age of 2 months and 5 months, following the manufacturer’s protocol. In brief, the meter was positioned horizontally on a heavy metal shelf (provided by the manufacturer), assembled with a grip grid. Mice were held by the tail and lowered toward the apparatus. The mice were allowed to grasp the metal grid only with their forelimbs and were then pulled backwards in the horizontal plane. Minimum one minute resting time was allowed between the readings. The maximum force of grip in grams was measured, and the average of four to six measurements were used for the analysis.

#### Hindlimb grip strength

This was measured using a grip strength meter (1027SM-D57; Chatillon). Mice were held on their backs and allowed to grasp the meter bar with the paws being assessed. Each mouse was then pulled gently, parallel to the bar, until the paw(s) released their grip. The maximum force immediately before release was recorded. Five trials were performed for each measurement. Average of the 5 trials were reported.

#### Hindlimb clasping test

Hind-paw clasping was assessed using a tail-suspension assay adapted from^87^. Briefly, mice were suspended by the tail and lifted 20-30 cm above a surface, clear of surrounding objects. Hindlimb position was observed for 10 s (maximum total observation time of 30 s). Scores were assigned as follows: “0”, if both hindlimbs consistently splayed outward away from the abdomen, with toes splayed; “1”, if only one hindlimb retracted near the abdomen for more than 50% of the time, or both hindlimbs partially retracted toward the abdomen without touching it; “2”, if both hindlimbs tended to be retracted toward and touching the abdomen, but not each other; “3”, if both hindlimbs fully clasped touching each other.

### Brain and spinal cord tissue collection

Anesthetized mice were transcardially perfused with ice-cold PBS followed by 4% paraformaldehyde (PFA) for approximately 5 min. Subsequently, the brain and spinal cord were removed and post-fixed in 4% paraformaldehyde (PFA) overnight at 4 °C and then moved into PBS for long storage. The brain and spinal cord tissue were sliced into 5 µm sections and paraffin embedded onto slides by the University of Chicago histology facility.

### Immunofluorescence staining of DPRs in brain and spinal cord

Formalin fixed paraffin embedded (FFPE) sections were deparaffinized in xylene and rehydrated through a series of ethanol solutions then washed with PBS. Antigen retrieval was performed in 10 mM sodium citrate buffer, pH 5.8 for 20 min. Following gentle wash under water for 5 min and 2XPBS washes, the tissue was permeabilized with 0.2% Triton X-100 in PBS for 5 min at room temperature. The sections were then blocked with 1% BSA, 2.5 % normal goat serum containing 0.075% Tween for 1 h at room temperature. Sections were immunostained with primary antibodies (**Table S4**) diluted in blocking buffer overnight at 4 °C and were subsequently washed three times with PBS. Fluorescent-tagged secondary antibodies diluted in blocking solution were incubated at room temperature for 1 h. The sections were thoroughly washed with PBS. Sections were incubated with 0.1% True black (Fisher BioReagents, BP109-10) for 30 seconds to quench the autofluorescence of lipofuscin and mounted with a coverslip using Prolong Diamond with DAPI mounting solution (ThermoFisher Scientific P36931). High magnification images were taken with Zeiss LSM 900 confocal system (60X magnification) and slides were scanned for quantification of DPRs using Olympus VS200 Research Slide Scanner (Olympus / Evident, Center Valley, PA) with a Hamamatsu ORca-Fusion camera (Hamamatsu Photonics, Skokie, IL). Individual images were created with the OlyVIA Viewer software with a similar area of coverage. Two to 4 images per mouse were taken from the cortex region of total 4 mice for quantification.

### Immunohistochemistry of DPRs in brain and spinal cord

Immunohistochemical staining was performed using 3,3’-diaminobenzidine (DAB) detection method. Following deparaffinization and rehydration, tissue sections underwent antigen retrieval and permeabilization as described above. Endogenous peroxidases were blocked using dual endogenous enzyme-blocking reagent (Dako) followed by 2xPBS washes and the tissues were then blocked with 2.5% normal goat serum for 30 minutes at room temperature. Sections were then incubated with primary antibodies at 4 °C overnight. After washing with 3xPBS, sections were incubated with an HRP-conjugated secondary antibody (ImmunoPress, Vector Labs) for 30 minutes at room temperature. The peroxidase reaction was visualized by incubating the slides with a DAB substrate (DAB substrate kit, Sigma cat. #) for 5-15 minute. The reaction was stopped by washing with deionized water followed by PBS. Sections were dehydrated through graded ethanol, cleared in xylene, and coverslipped with Vectamount Express permanent mounting solution (Vector Labs, cat. # H-5700-60).

### RNA isolation, cDNA synthesis, and RT-qPCR

Total RNA from brain cortex tissue (30mg) was isolated by column-based RNA extraction method, followed by DNase I treatment to remove residual genomic or AAV vector DNA (QIAGEN RNeasy kit, Cat no. / ID. 74104). 1 microgram of RNA was used for cDNA synthesis with the SuperScript IV First-Strand Synthesis System (Thermo Fisher Scientific, Cat. # 18091050). Quantitative RT-PCR was performed using Power SYBR Green PCR Master Mix (Thermo Fisher Scientific, cat. # 4367659) with primers listed in **Table S3**, on a QuantStudio 3 Real-Time PCR System (Applied Biosystems). Relative expression was calculated by the ΔΔCt method, normalized to reference genes (*Gapdh, Rpl13a, Map2*), using the Applied Biosystems qPCR Analysis Module on the Thermo Fisher Cloud platform. Relative transcript levels were calculated using the ΔΔCt method after normalization to the indicated housekeeping gene. Data are presented as fold change relative to the appropriate control group.

### RNA fluorescence in situ hybridization

LNA DNA probes were used against the antisense hexanucleotide repeat expanded RNAs (Exiqon, Inc.). The probe sequence for detecting antisense RNA foci is: TYE563-GGGGCCGGGGCCGGGG. All hybridization procedures were performed under RNase-free conditions. Paraffin-embedded tissue sections were first deparaffinized in xylene and rehydrated through a graded ethanol series followed by washes in 2×DEPC-treated water. Sections were permeabilized with 0.2% Triton X-100 in 1×DEPC-PBS for 10 minutes and subsequently washed twice in saline-sodium citrate (SSC) buffer for 10 minutes each. For detection of antisense RNA foci, tissue sections were incubated overnight at 66 °C in a dark, humidified chamber with a denatured, fluorescently labeled 40 nM LNA probe diluted in hybridization buffer containing 50% formamide, 50% dextran sulfate, 2×SSC, 50 mM sodium phosphate buffer (pH 7.0), and 200 mM vanadyl ribonucleoside complex (VRC). Following hybridization, slides were washed twice at room temperature in 2×SSC containing 0.1% Tween-20 for 10 minutes each followed by a high-stringency wash in 0.1×SSC at 65 °C for 10 minutes in the dark. Sections were then coverslipped using mounting medium containing DAPI for nuclear counterstaining.

### Immunohistochemistry for astrocytosis and microgliosis

Brain sections were deparaffinized using standard xylene/ethanol progressive washes. Subsequently, antigen retrieval was conducted in Antigen Decloaker (Biocare Medical) for 30 minutes. Samples were stained using indirect immunohistochemistry with a primary antibody GFAP (Sigma, 1:1000 dilution) or IBA1 (Novus Biologicals, 1:1000 dilution), and subsequent staining with DAB. Slides were mounted with Vectamount Express mounting medium (Vector Laboratories). Imaging was performed at the University of Chicago Integrated Light Microscopy Core RRID: SCR_019197 using Olympus VS200 Research Slide Scanner (Olympus / Evident, Center Valley, PA) with a Hamamatsu ORca-Fusion camera (Hamamatsu Photonics, Skokie, IL). Individual images were obtained with the OlyVIA Viewer software with the same area of coverage (Olympus / Evident, Center Valley, PA). Images were processed using a custom ImageJ macros for uniform thresholding (macros deposited in github). In a single mouse brain, six areas from the cortex in the rostral brain and six cortex areas from the caudal brain were averaged. In situations where both rostral and caudal brain samples were not available, only the caudal or rostral brain areas were averaged. Post image analysis for astrocytosis includes a logit transformation 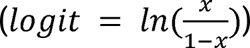 for averages to satisfy equal variance assumption for one-way ANOVA. Microgliosis data did not need transformation to satisfy equal variance assumption.

### Neuromuscular Junction Integrity and DPR Analysis

At ∼2.5 months post injection, mice were perfused with 4% PFA and PBS under isoflurane anesthesia and post-secondary anesthesia confirmation with toe pinch. Gastrocnemius muscles were dissected in accordance with anatomical markers (i.e. achilles tendon). Muscles were pinned on a silicone plate with small pins and incubated in 4% PFA for 1 hour. Post fixation, muscles were cryoprotected overnight in a 30% sucrose solution and subsequently cryofrozen in a 1:1 OCT: 30% sucrose mixture. Muscles were cryosectioned into 35 μm slices and stained for NMJ markers SV2 and NF for nerve terminal, alpha bungarotoxin for AChR post-synaptic density, and HA tag for poly-PR DPR visualization. See (**Table S4**) for list of antibodies. Images were taken utilizing a Zeiss LSM Confocal microscope with Airyscan 2 at 63x oil immersion utilizing 4x averaging.

All images were analyzed utilizing ImageJ. For NMJ analyses, presynaptic and postsynaptic integrity was analyzed. Pre-synaptically, NMJs were categorically scored as “innervated”, “partially innervated”, or “fragmented”. Presynaptic dysfunction quantifications included both partially innervated and denervated NMJs. Post-synaptically, AChR area was measured. For poly-PR analysis, FIJI was used to determine the accumulation of DPR at the neuromuscular junction. Background fluorescence was removed using the FIJI background tool set to 50.0 rolling units. Area and mean intensity of the poly-PR was determined using the “measure” function of the region of interest as determined by AChR post-synaptic density. Images were converted to binary and thresholded utilizing the “Triangle” thresholding algorithm. Particles were then analyzed for count, % area of coverage, and Integrated Density to determine degree of accumulation of poly-PR. All images unable to be segmented by the Triangle threshold were categorized as zero accumulation if histogram criteria were not upheld.

### Statistical analysis

#### C. elegans analyses

Data are mean ± s.e.m. Statistical comparisons used one-way ANOVA with Šidák’s multiple comparisons test unless otherwise stated.

#### Mouse analyses

For RT-PCR analysis, one-way ANOVA with Dunnett’s multiple comparison test. For poly-PR quantification in the brain, data are shown as mean ± s.e.m. and each dot represents one cortical field area from 4 different mice. One-way ANOVA followed by Šidák’s multiple comparisons test (c, d), and Dunnett’s multiple-comparisons test (b, e). p values shown for significant comparisons; ns, not significant.

For behavioral studies, data from grip strength were analyzed with GraphPad Prism (v10.6.1)0 software using one-way ANOVA followed by Šidák’s or Tukey’s multiple comparisons test. Open field test data were analyzed using two-way ANOVA followed by Tukey’s multiple comparisons test. Statistical analysis was conducted with GraphPad Prism (v10.5.0) software.

---

**Figure S1:**
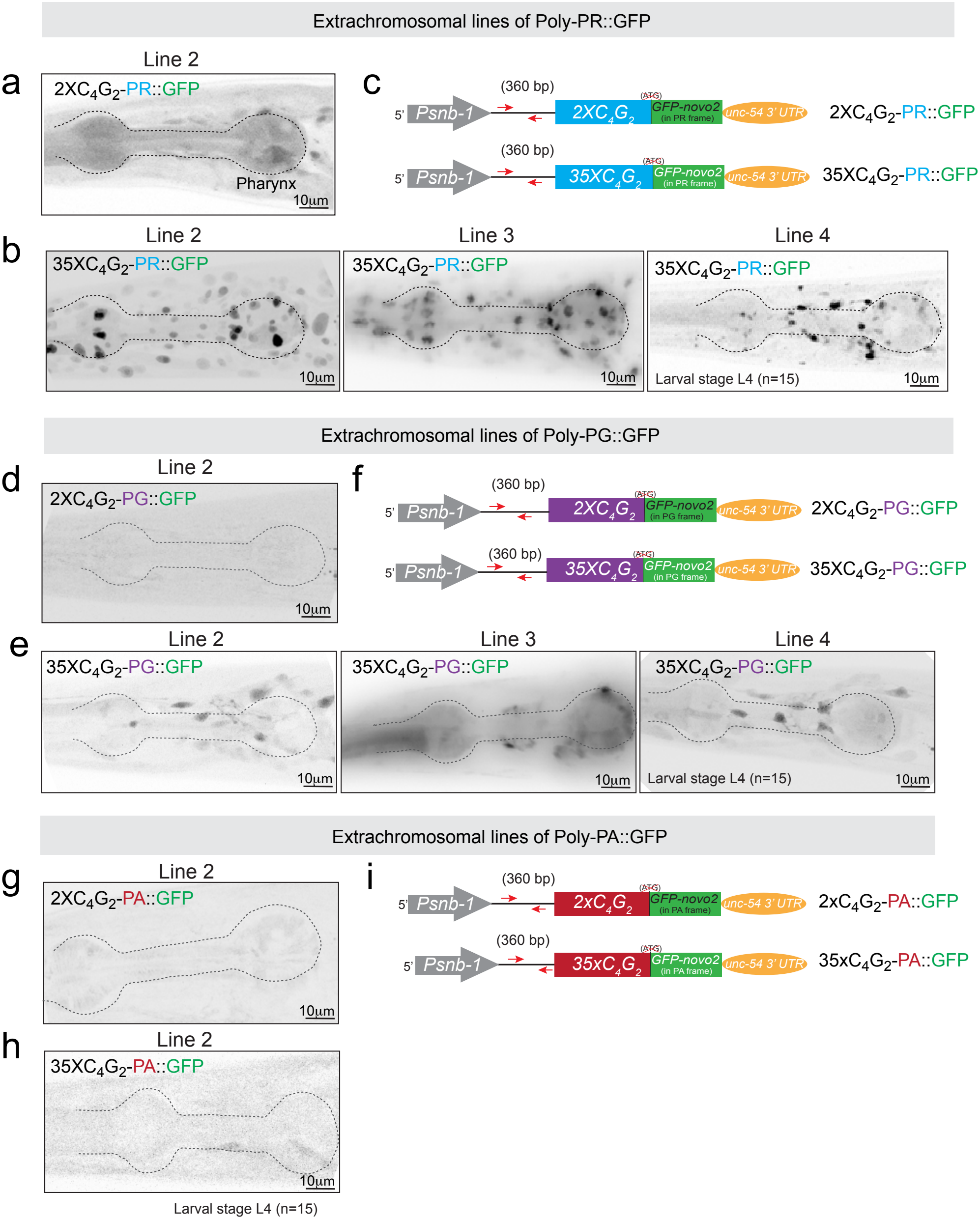
The *snb-1* promoter drives PR, PG and PA expression in *C. elegans* extrachromosomal lines. Representative images of head region of L4 animals, carrying extrachromosomal 2XC_4_G_2_ or 35XC_4_G_2_ transgenes with GFP in frame with poly-PR (a, b), poly-PG (d, e), or poly-PA (g, h); corresponding construct schematics are shown in (c, f, i). Dashed lines outline the pharynx. Three independent lines are shown for 35XC4G2 poly-PR and poly-PG, and one line for each of the poly-PA constructs. n = 15 animals/line. Scale bar, 10 µm. UTR, untranslated region.

**Figure S2:**
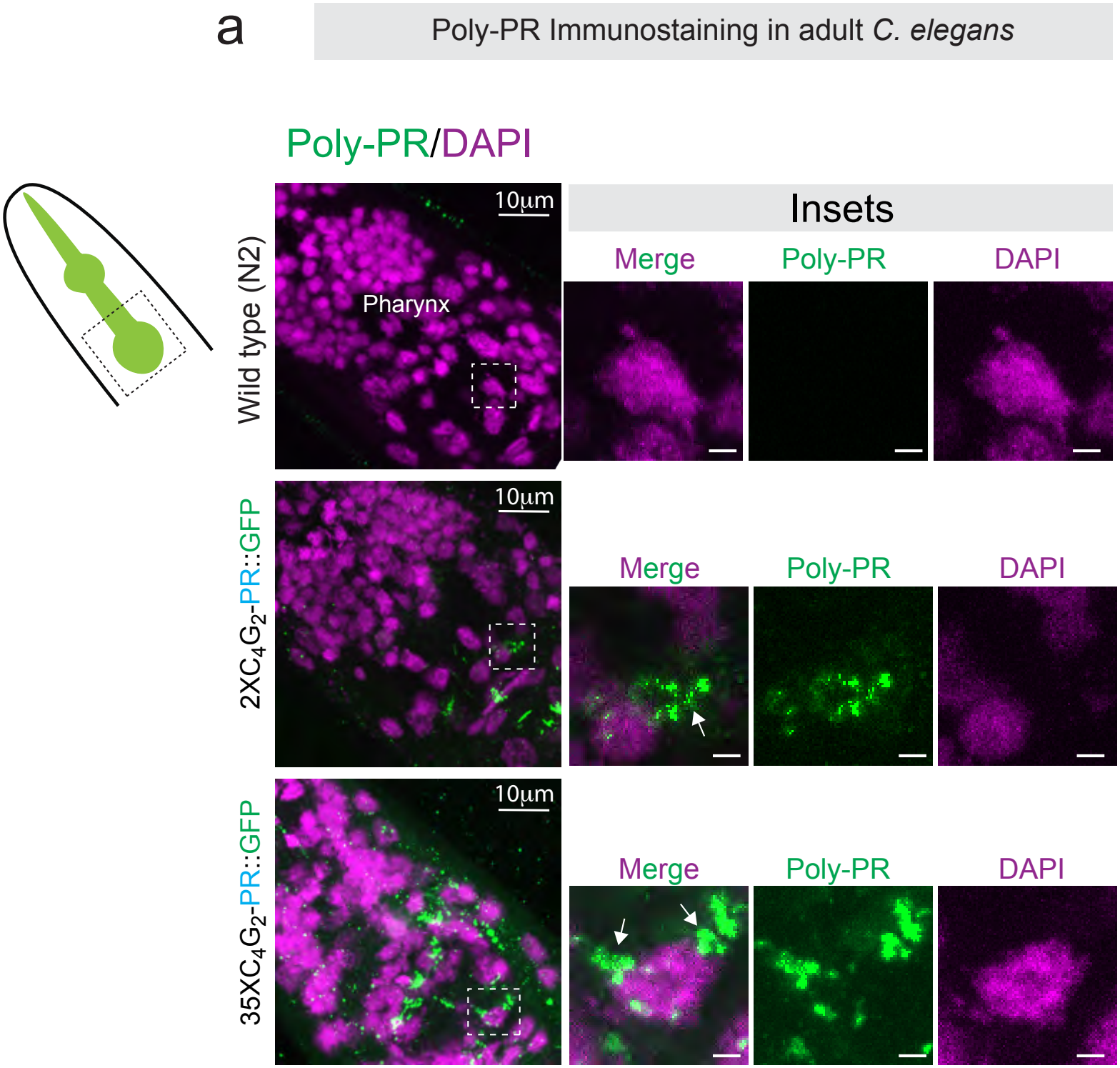
Antibody immunostaining confirms poly-PR protein expression in antisense C_4_G_2_ *C. elegans* transgenic lines. Representative confocal images of head region of wild type(N2), 2XC4G2-PR::GFP and 35XC4G2-PR::GFP adults stained for poly-PR (green; Millipore, 1:25) and DAPI (magenta).The schematic indicates the imaged region.Dashed boxes mark areas magnified in the insets; white arrows mark poly-PR puncta. Pharynx is labeled in the N2 image. n = 20 animals/genotype. Scale bars, 10 µm.

**Figure S3:**
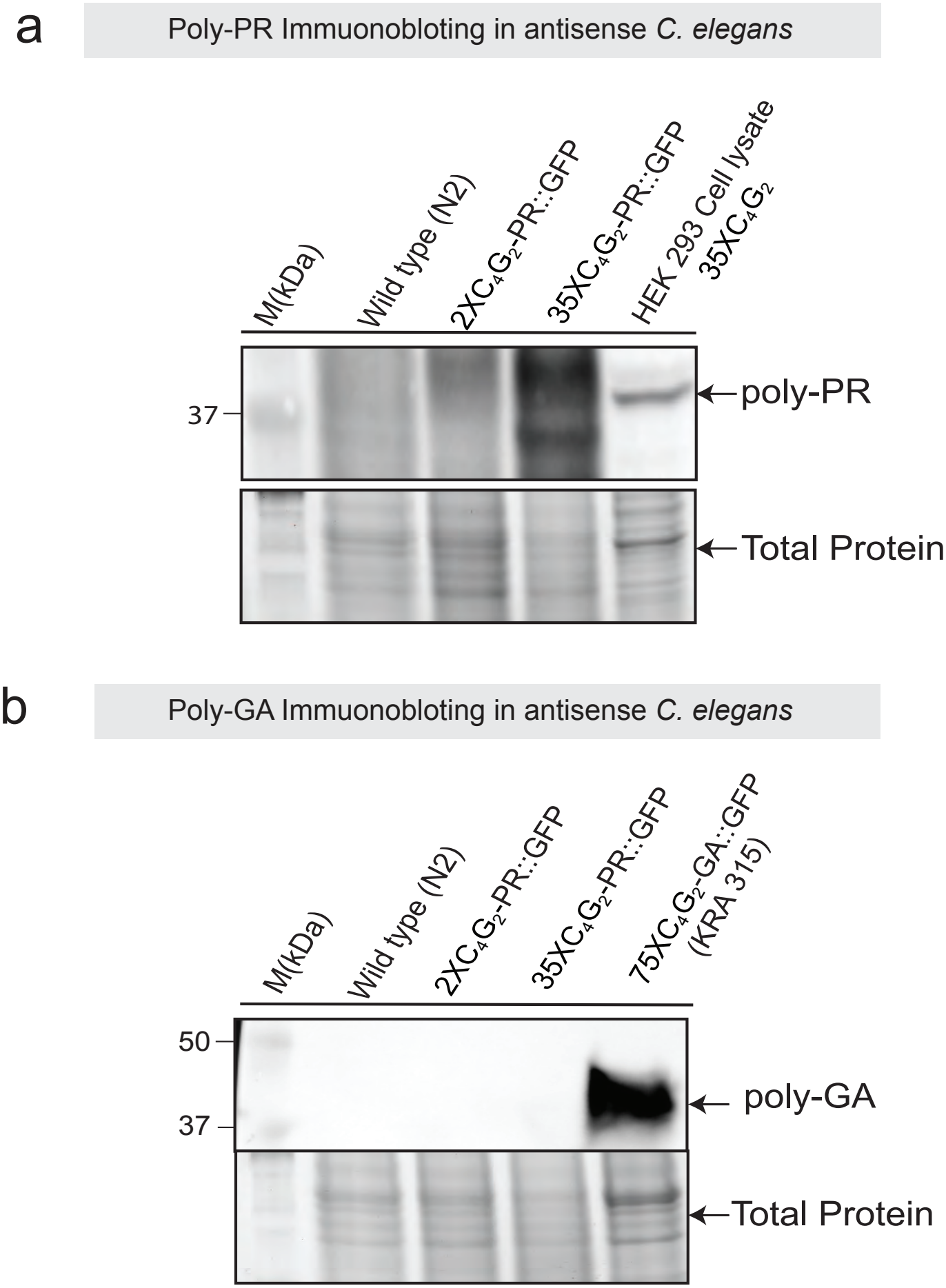
Antisense 35XC4G2 *C. elegans* express poly-PR but no detectable sense-frame poly-GA. (a) Poly-PR immunoblot of lysates from wild-type (N2), 2XC4G2-PR::GFP and 35XC4G2-PR::GFP animals. HEK293 cells transfected with 35XC4G2 serve as the positive control. (b) Poly-GA immunoblot of N2, 2XC4G2-PR::GFP and 35XC4G2-PR::GFP animals. Sense 75XC4G2-GA::GFP animals (KRA315) serve as the positive control. Arrows mark poly-PR and poly-GA. Total protein stain (stain-free) is shown below each blot. Molecular weight markers are in kDa.

**Figure S4:**
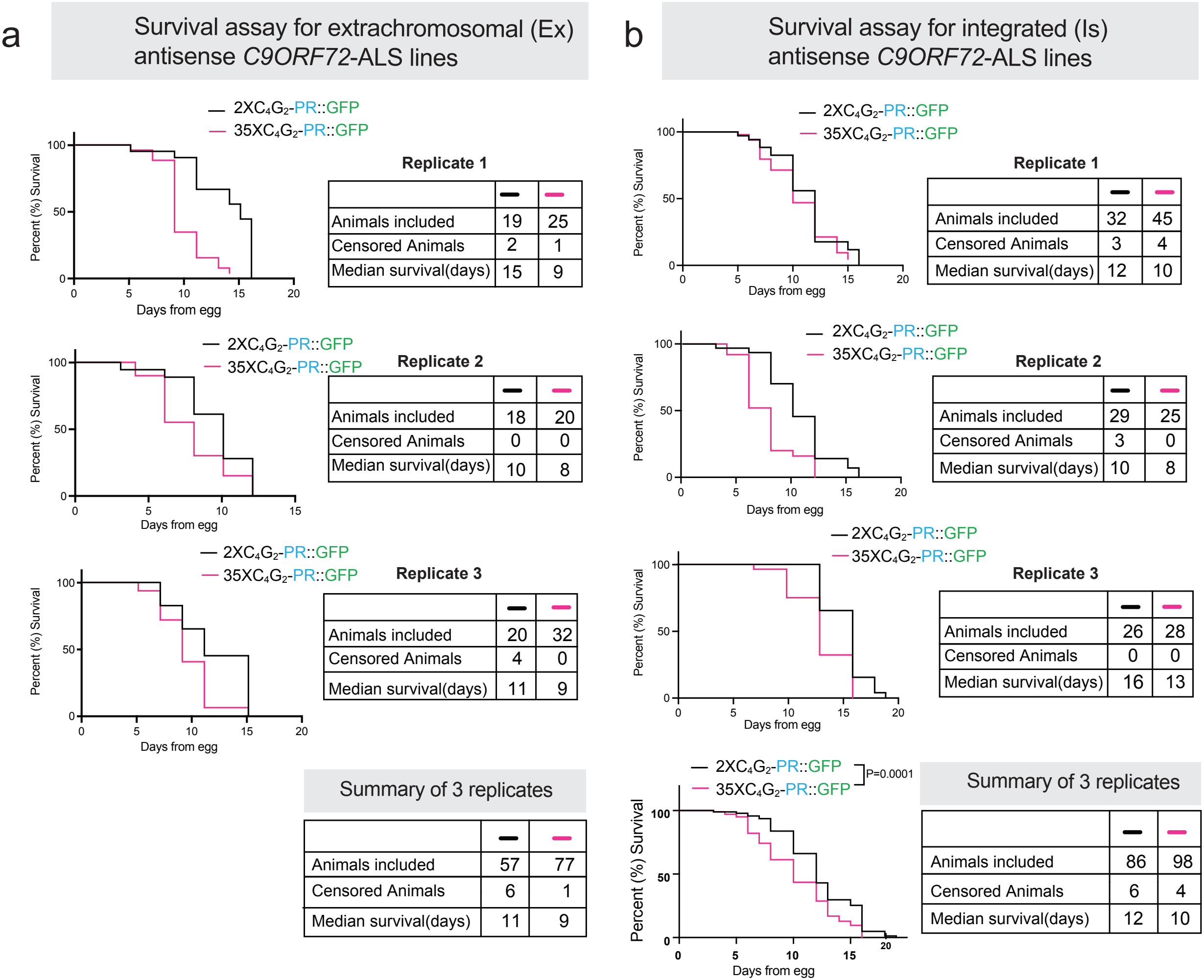
Kaplan-Meier survival analysis of antisense C_4_G_2_ repeat *C. elegans* transgenic lines. (a) Extrachromosomal lines 2XC4G2-PR::GFP (KRA851, black) and 35XC4G2-PR::GFP (KRA823, pink). (b) Integrated lines 2XC4G2-PR::GFP (KRA858, black) and 35XC4G2-PR::GFP (KRA844, pink). Curves are shown for each of three independent replicates.The summary panel (bottom right) shows pooled data from three independent biological replicates; individual replicate curves and data tables are shown separately (Replicates 1–3).Tables list animals included, censored animals and median survival (days). Survival was compared by the Mantel-Cox log-rank test; p value as indicated.

**Figure S5:**
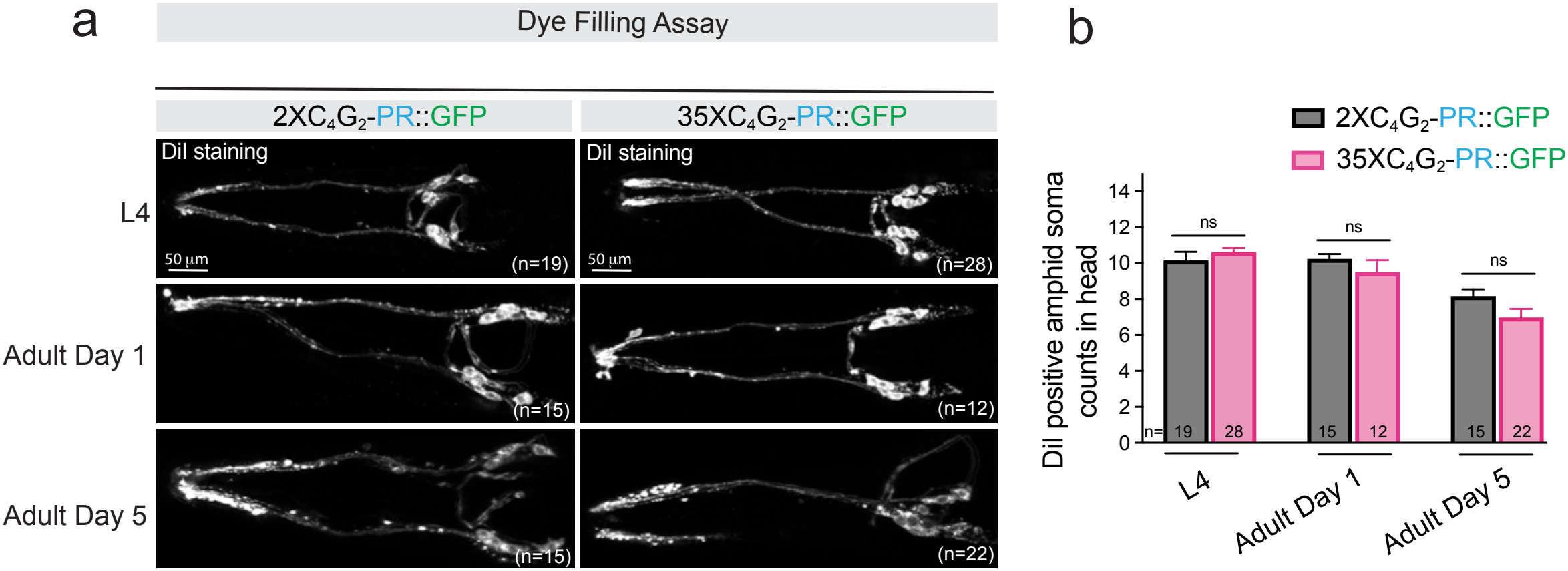
Amphid sensory neuron integrity is preserved in antisense 35XC_4_G_2_ animals. (a) Representative images of DiI staining in 2XC4G2-PR::GFP and 35XC4G2-PR::GFP animals at L4, adult day 1 and adult day 5.. DiI is selectively taken up by amphid sensory neurons through their ciliated endings; loss of dye filling indicates structural damage to cilia or the amphid channel. Anterior is left.n is indicated on each image. Scale bar, 50 µm (all images). (b) Number of DiI-positive amphid neurons per animal. Bars show mean ± s.e.m.;one-way ANOVA with Tukey’s multiple-comparisons test; ns, not significant.

**Figure S6:**
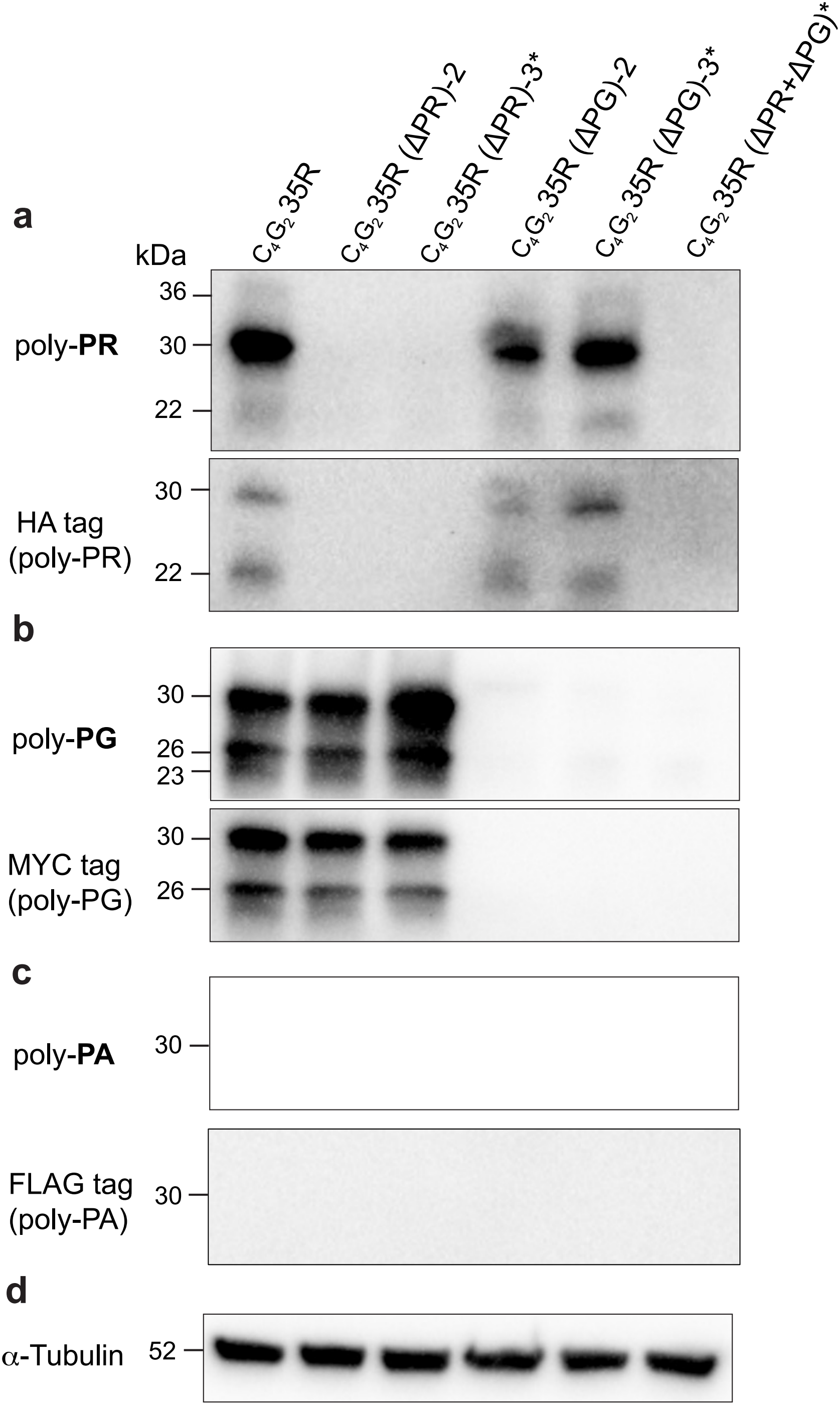
***In vitro* testing of AAV9 shuttle vectors.** Cropped western blots from HEK293 cells transfected with the indicated constructs (as in main figure). (a) poly-PR and HA-tag(in frame with poly-PR) are detected in C_4_G_2_35R and C_4_G_2_35R(ΔPG) but not in other constructs. (b) poly-PG and Myc-tag (in frame with poly-PG) are detected in C_4_G_2_35R but not in C_4_G_2_35R(ΔPG). (c) poly-PA and Flag-tag (in frame with poly-PA) are not detectable in any construct. (d) α-Tubulin as loading control. Asterisk indicates the plasmid clones used for AAV9 production. Δ indicates ATG/frame mutation of the stated dipeptide (as in main figure).Molecular weights are in kDa.

**Figure S7:**
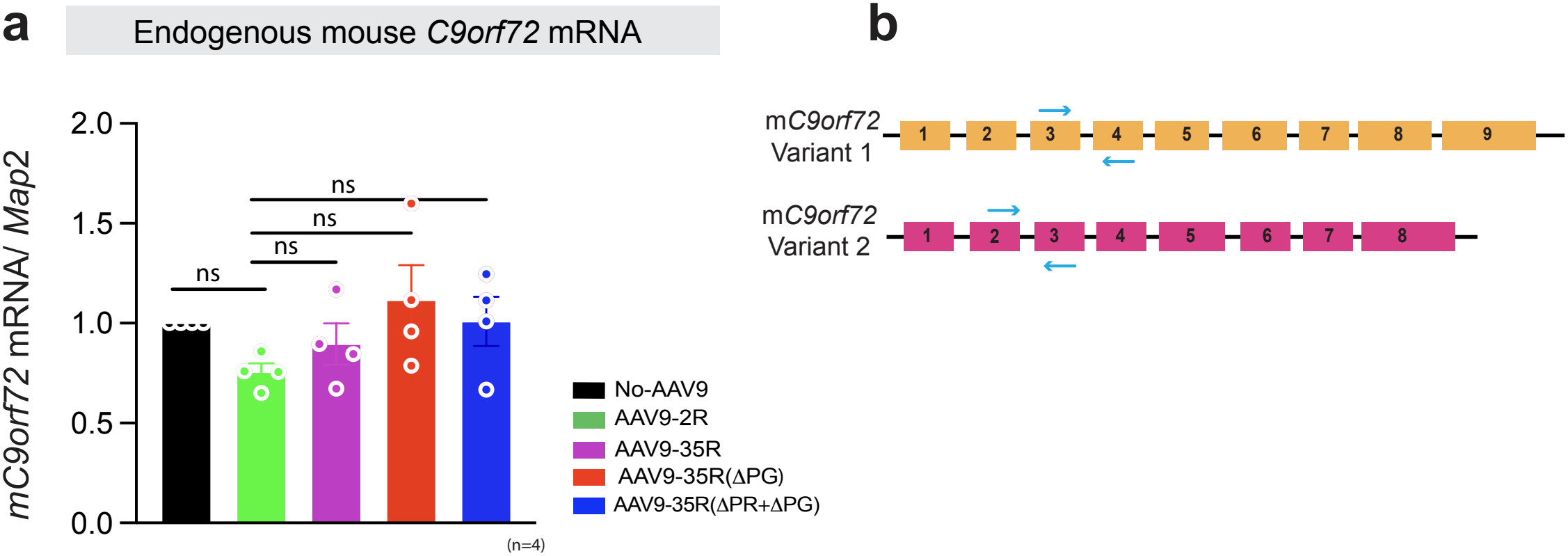
Comparable expression of endogenous mouse *C9orf72* transcript in antisense mouse model. a) RT-qPCR of mouse endogenous C9orf72 mRNA in cerebral cortex at 2 months (post-injection) in the indicated AAV9 constructs. Expression was normalized to *Map2*.Points are individual animals (n = 4 per group); bars show mean ± s.e.m. One-way ANOVA with Tukey’s multiple-comparisons test; ns, not significant. (b) Schematic of mouse *C9orf72* variants 1 and 2 with exons numbered and qPCR primer positions (blue arrows).qPCR primers bind to both variants.

**Figure S8:**
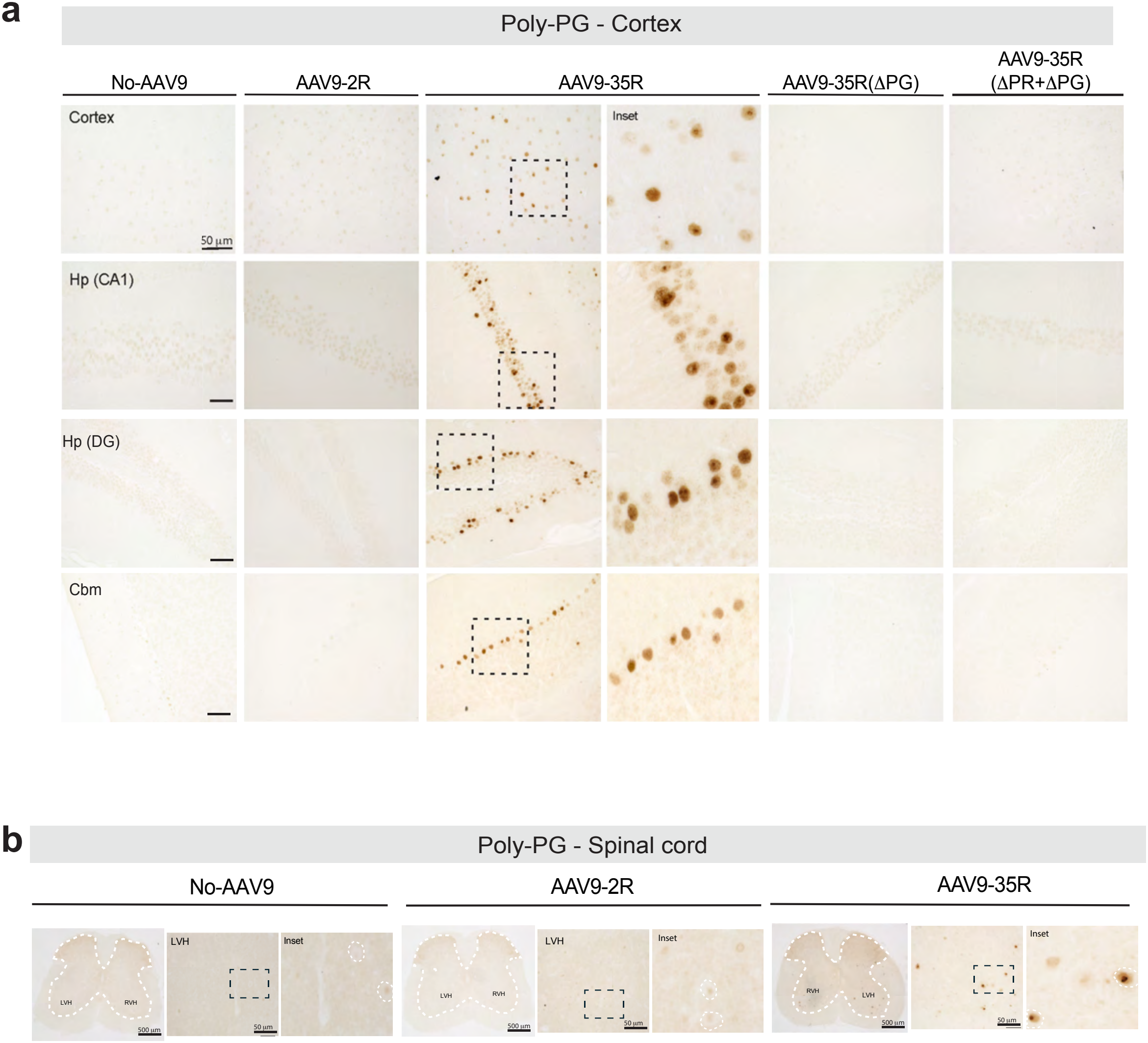
Poly-PG expression in cortex and spinal cord of AAV9-injected mice. (a) Poly-PG immunostaining in cortex, hippocampus (Hp; CA1 and dentate gyrus, DG) and cerebellum (Cbm) of mice injected with the indicated AAV9 constructs.(b) Poly-PG immunostaining in lumbar spinal cord of No-AAV9, AAV9-2R and AAV9-35R mice.Dashed boxes mark regions shown at higher magnification (Inset). LVH, left ventral horn; RVH, right ventral horn. Scale bars, 50 µm (a, b and insets) and 500 µm (spinal cord overview).

**Figure S9:**
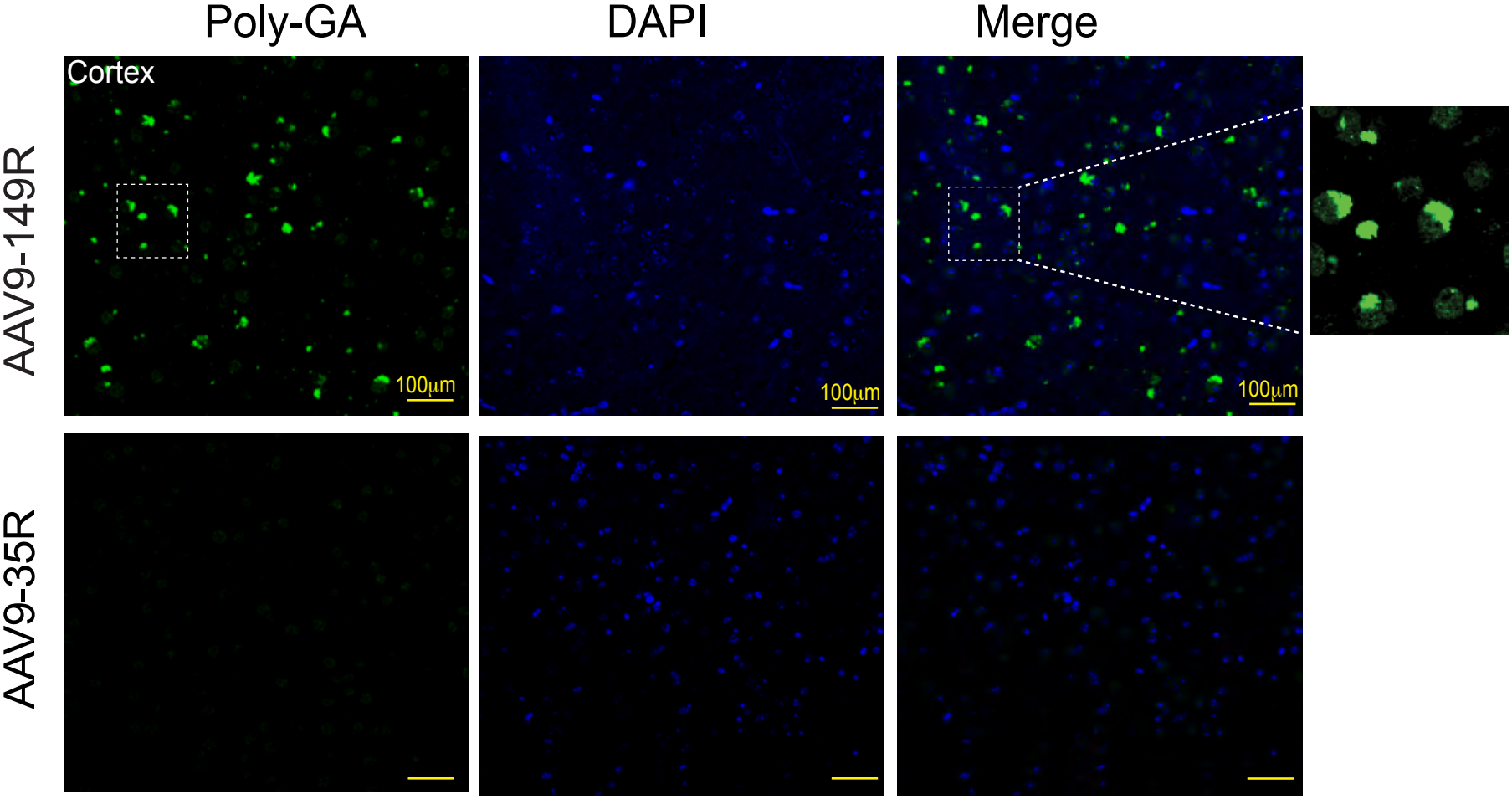
Poly-GA immunofluorescence in cortex of AAV9-149R and AAV9-35R mice. Staining for poly-GA (green) and DAPI (blue).The dashed box marks the region magnified on the right. Images were acquired with identical settings. Representative immunofluorescence images of cortex from mice injected with an AVV9 vector expressing 149 G_4_C_2_ sense repeats (top) or an AAV9 expressing 35 C4G2 antisense repeats (bottom). Scale bar:100 μm.

**Figure S10.**
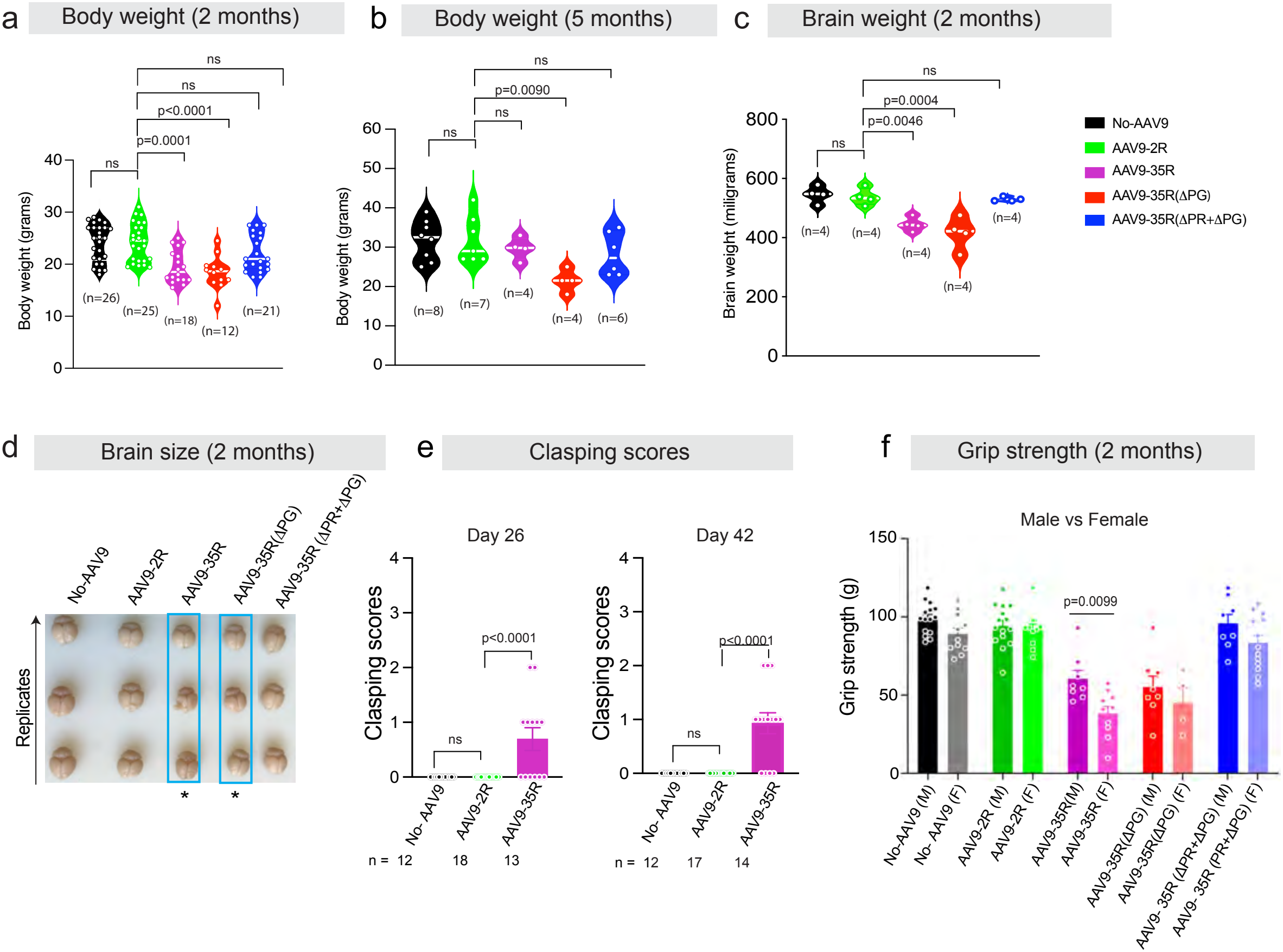
Body weight, brain size, and motor function in AAV9 antisense C9ORF72 mice. (a, b) Body weight at 2 months (a) and 5 months (b). Violin plots show individual animals with median and interquartile range; n is indicated. (c) Brain weight at 2 months (n = 4 per group). (d) Representative whole-brain photographs at 2 months (3 per group); asterisks indicate visibly reduced brain size in indicated groups. (e) Clasping score at day 26 and day 42. (f) Forelimb grip strength at 2 months by sex (M, male; F, female). Each dot is one animal. Data are mean ± s.e.m.; one-way ANOVA followed by Dunnett’s multiple comparisons test (a,b); one-way ANOVA with Šídák’s multiple comparisons test (c,e); two-way ANOVA followed by Tukey’s multiple comparisons test (f); p values as indicated.

**Figure S11:**
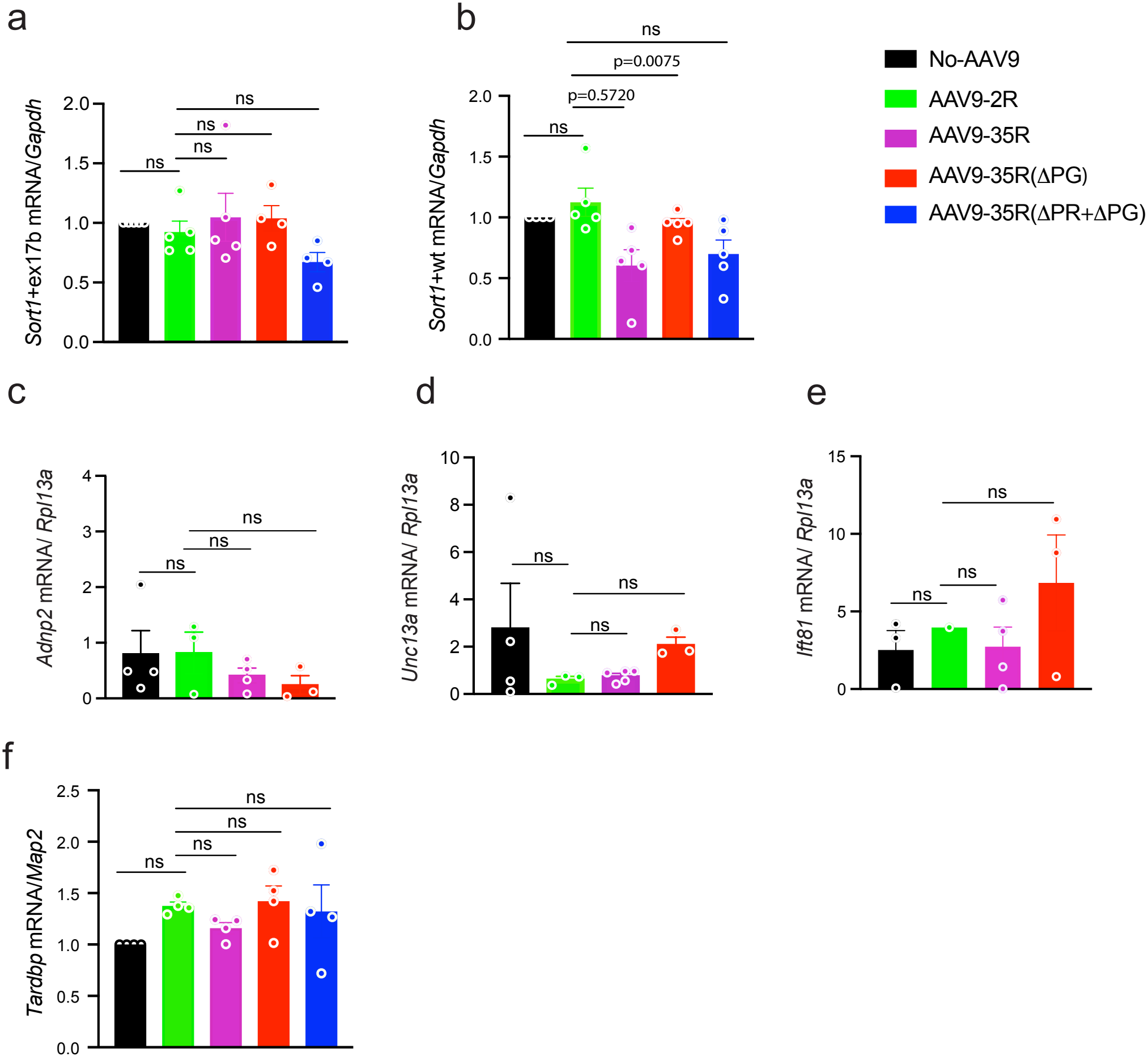
RT-qPCR of *Tardbp* and TDP-43 cryptic exon targets in the cortex. RT-qPCR of cerebral cortex from the indicated AAV9 groups at 2 months. (a) *Sort1*+ex17b, and (b) total *Sort1* (*Sort1*+wt (b), normalized to *Gapdh*. (c) *Adnp2*, (d) *Unc13a* and (e) *Ift81*, normalized to *Rpl13a*. (f) *Tardbp* transcript levels, normalized to *Map2*. Values are relative to AAV9-2R (2^(−ΔΔCt)). n = 4-5 per group. Samples with undetectable amplification are not plotted. Data are mean ± s.e.m. Kruskal-Wallis test and post-hoc Dunn’s multiple comparison test (a, b, f) or one-way ANOVA with Tukey’s multiple comparisons test (c-e).One-way ANOVA with “Šídák’s multiple comparisons test.

**Figure S12.**
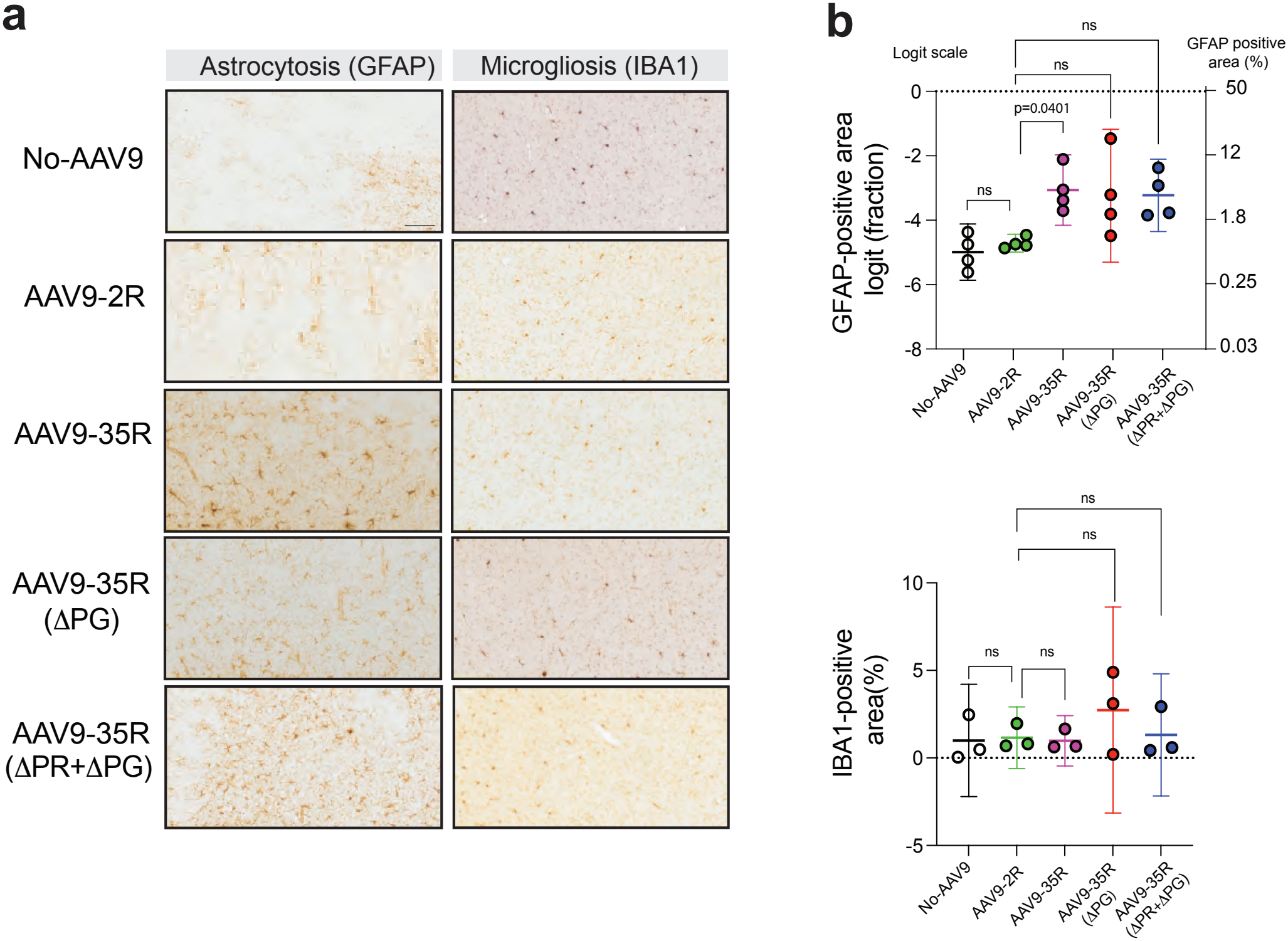
GFAP and IBA1 immunostaining in cortex of AAV9-injected mice at 2 months. (a) Representative cortical images from No-AAV9, AAV9-2R, AAV9-35R, AAV9-35R(ΔPG) and AAV9-35R(ΔPR+ΔPG) mice stained for astrocytes (GFAP) and microglia (IBA1). (b) Quantification of GFAP-positive area (n = 4 mice per group) and IBA1-positive area (n = 3 mice per group).GFAP-positive area is plotted on a logit scale; approximate percent area is indicated on the right axis.Points are individual mice; lines show mean with 95% CI. One-way ANOVA with Dunnett’s multiple-comparisons test; p value as indicate; ns, not significant.

