## Supplementary material for "Antisense-only animal models of *C9ORF72* ALS/FTD: Blocking antisense DPR translation rescues disease phenotypes": Table S1

Summary of Behavioral Findings Across Experimental Groups

*Table 1. Summary of key behavioral and biochemical outcomes across all experimental cohorts.*

| **Group** | **PR Accum.** | **Grip Strength** | **Total Distance** | **Ambulatory Count** | **Stereotypic Count** | **Phenotype** |
| --- | --- | --- | --- | --- | --- | --- |
| No- AAV9 | — | Normal | Normal | Normal | Normal | Absent |
| AAV9-2R | Diffused | Normal | Normal | Normal | Normal | Absent |
| AAV9-35R | **Present** | **↓ Reduced*** | **↑ Elevated*** | **↑ Elevated*** | **↑ Elevated*** | **Present** |
| AAV9-35R (ΔPG) | **Present** | **↓ Reduced*** | **↑ Elevated*** | **↑ Elevated*** | **↑ Elevated*** | **Present** |
| AAV9-35R (ΔPR+ΔPG) | — | Normal | Normal | Normal | Normal | Absent |

** Statistically significant (p < 0.05) versus No-injection and 2R controls. ↑ = increased; ↓ = decreased; — = not applicable or not detected.*
