## Supplementary material for "Antisense-only animal models of *C9ORF72* ALS/FTD: Blocking antisense DPR translation rescues disease phenotypes": Table S2

| **Table S2: List of *C. elegans* strains used in this study** | | |
| --- | --- | --- |
| **Strain name** | **Source** | **Identifier** |
| *C. elegans*: Wild-type N2 | Caenorhabditis Genetics Center (CGC) N2; (<https://cgc.umn.edu/>) | WormBase ID: WBStrain00000001 |
| *C. elegans*: Strain OH15568: unc-17(ot907 [unc-17::mKate2::3xFLAG]) IV | CGC | WB Strain: [OH15568](https://www.wormbase.org/species/c_elegans/strain/WBStrain00029931#03--10) |
| *C. elegans*: Strain KRA844: *kasIs12 [pSnb1-360bp 5’-35R C4G2 -GFP novo2 (****PR****)-Unc54 +rol-6-line 1-15-17]* | This study | KRA844 |
| *C. elegans*: Strain KRA 858:*kasIs16[pSnb1-360bp 5’-2R C4G2 -GFP novo2 (****PR****)-Unc54 + rol-6- line 1.7]* | This study | KRA858 |
| *C. elegans*: Strain KRA1077 :*KRA 844;unc-17(ot907 [unc-17::mKate2::3xFLAG]) IV* | This study | KRA1077 |
| *C. elegans*: Strain KRA1076 :*KRA 858;unc-17(ot907 [unc-17::mKate2::3xFLAG]) IV* | This study | KRA1076 |
| *C. elegans*: Strain KRA1074 *:KasEx391 [pSnb1-360bp 5’-35R C4G2 -GFP novo2 (****PA****)-Unc54 + rol-6-line 6.16]-GFP good* | This study | KRA1074 |
| *C. elegans*: Strain KRA1075 *:KasEx392 [pSnb1-360bp 5’-2R C4G2 -GFP novo2 (****PA****)-Unc54 + rol-6]* | This study | KRA1075 |
| *C. elegans*: Strain KRA819: *KasEx287 [pSnb1-360bp 5’-35R C4G2 -GFP novo2 (****PG****)-Unc54 +ROL-6]* | This study | KRA819 |
| *C. elegans*: Strain KRA820: *KasEx288 [pSnb1-360bp 5’-35R C4G2 -GFP novo2 (****PG****)-Unc54 +ROL-6]* | This study | KRA820 |
| *C. elegans*: Strain KRA821: *KasEx289 [pSnb1-360bp 5’-35R C4G2 -GFP novo2 (****PG****)-Unc54 +ROL-6]* | This study | KRA821 |
| *C. elegans*: Strain KRA822: *KasEx290 [pSnb1-360bp 5’-35R C4G2 -GFP novo2 (****PG****)-Unc54 +ROL-6]* | This study | KRA822 |
| *C. elegans*: Strain KRA846: *KasEx309 [pSnb1-360bp 5’-2R C4G2 -GFP novo2 (****PG****)-Unc54 +ROL-6]* | This study | KRA846 |
| *C. elegans*: Strain KRA848: *KasEx311 [pSnb1-360bp 5’-2R C4G2 -GFP novo2 (****PG****)-Unc54 +ROL-6]* | This study | KRA848 |
| *C. elegans*: Strain KRA823: *KasEx291 [pSnb1-360bp 5’-35R C4G2 -GFP novo2 (****PR****)-Unc54 +ROL-6-line 1-15-5]* | This study | KRA823 |
| *C. elegans*: Strain KRA824: *KasEx292 [pSnb1-360bp 5’-35R C4G2 -GFP novo2 (****PR****)-Unc54 +ROL-6-line 1-5-6]* | This study | KRA824 |
| *C. elegans*: Strain KRA825: *KasEx293 [pSnb1-360bp 5’-35R C4G2 -GFP novo2 (****PR****)-Unc54 +ROL-6-line 1-5-12]* | This study | KRA825 |
| *C. elegans*: Strain KRA826: *KasEx294 [pSnb1-360bp 5’-35R C4G2 -GFP novo2 (****PR****)-Unc54 +ROL-6-line 1-5-17]* | This study | KRA826 |
| *C. elegans*: Strain KRA850: *KasEx313 [pSnb1-360bp 5’-2R C4G2 -GFP novo2 (****PR****)-Unc54 +ROL-6 - line 1.7] 2R PR GFP* | This study | KRA850 |
| *C. elegans*: Strain KRA851: *KasEx314 [pSnb1-360bp 5’-2R C4G2 -GFP novo2 (for PR)-Unc54 +ROL-6 - line 5.5] 2R PR GFP* | This study | KRA851 |
