## Supplementary material for "Antisense-only animal models of *C9ORF72* ALS/FTD: Blocking antisense DPR translation rescues disease phenotypes": Table S3

| ***C. elegans* primers** |  |
| --- | --- |
| C9AS-MA-F_360bp | GATGCAGGCAATTCCACCAG |
| C9AS-MA-R_360bp | CTCAGAGCTCGACGCATTTT |
| act-1_qPCRPrimer_F_Nidhi | CCAGGAATTGCTGATCGTATGCAGAA |
| act-1_qPCRPrimer_R_Nidhi | TGGAGAGGGAAGCGAGGATAGA |
| Unc-119_qPCR primer_F | CGAATGATTGAACGGCGGCACTTTTTCAAGG |
| Unc-119_qPCR primer_R | GTCGTCCATGAGTTGTTGTGAAAGTTG |

**Table S3: Primer list for this study**

| **Mouse primers** |  |
| --- | --- |
| Primer _F_GAPDH | TGTGTCCGTCGTGGATCTGA |
| Primer_R_GAPDH | CCTGCTTCACCACCTTCTTGA |
| C9AS-MA-F_1000bp | GGTTCGCTAGGAACCCGAGACGGTC |
| C9AS-MA-R_1000bp | GCATTGCTGCCCTCATATGC |
| Mouse C9orf72- F | AGCTGTCACGAAGGCTTTCTTC |
| Mouse C9orf72- R | GCTGCCAACTACAACGGAACA |
| Mouse Map2_F | GCCAGCCTCGGAACAAACA |
| Mouse Map2_F | GCTCAGCGAATGAGGAAGGA |
| Mouse s2Sort1_Total_F | CGTGTTCCCTGGAGGACTTCCT |
| Mouse s2Sort1_Total_R | TTCAGGCTGCTCCACGCACT |
| Mouse s2Sort1_WT_F | CCCCACAAAGCAGAATTCCAAGTC |
| Mouse s2Sort1_WT_R | TGACAAGCATCAGTCCCACGAT |
| Mouse s2Sort1_ex17_F | AAATCCCAGGAGACAAATGC |
| Mouse s2Sort1_ex17_R | GAGCTGGATTCTGGGACAAG |
| Mouse Tardbp_F | GGGGCAATCTGGTATATGTTG |
| Mouse Tardbp_R | TGGACTGCTCTTTTCACTTTCA |
| Mouse Adnp2_F | TGCAAGGAGCTGATGAAGGAG |
| Mouse Adnp2_R | TGCACTCTGCTTAGCCTTCC |
| Mouse Unc13a_F | CAGACACTGAGAATCTCAAG |
| Mouse Unc13a_R | CAGGCGGTTGATCTCAAACATGA |
| Mouse_Ift81_ F | ACCGGTCCAAATTAGAGCAGG |
| Mouse_Ift81_R | TGCTTTGCCTTCTGAGTGCT |
| Mouse_Synj2bp_F | GGGTGATAAGATCCTCTCGGG |
| Mouse_Synj2bp_F | TCTTCCTGAGGACCTCCGTT |
| Mouse_Rpl13a_F | AGCCTACCAGAAAGTTTGCTTAC |
| Mouse_Rpl13a_R | GCTTCTTCTTCCGATAGTGCATC |
